# Platelet-rich fibrin promotes tendon matrix remodeling with enhanced lysyl oxidase activity and collagen maturation

**DOI:** 10.64898/2026.12.09.772301

**Authors:** Yoshiyuki Senga, Akinobu Nishimura, Daisuke Katoh, Naoto Yamaguchi, Koki Yamazaki, Kento Mizutani, Yuki Fujikawa, Takahiro Iino, Kagura Chiba, Masaki Hirukawa, Ami Kobayashi, Keiichi Miyamoto, Keiichi Yamanaka, Akihiro Sudo, Masahiro Hasegawa

## Abstract

Achilles tendon rupture is a common and serious musculoskeletal injury associated with prolonged and often incomplete functional recovery. Pathological tendon elongation compromises mechanical properties and functional performance. However, the cellular and molecular mechanisms underlying this elongation remain poorly understood, and effective therapeutic strategies to prevent it have yet to be established. We investigated platelet-rich fibrin (PRF), a second-generation platelet concentrate with prolonged growth factor release, to prevent pathological tendon elongation and promote tendon repair. Using a rat Achilles tendon rupture model, we demonstrate that PRF suppresses pathological tendon elongation, improves locomotor recovery, and enhances the mechanical strength of healing tendons. Histological analyses revealed enhanced cellular proliferation and improved extracellular matrix organization in PRF-treated tissues. Mechanistically, PRF promoted early tenocyte proliferation by activating fibroblast growth factor receptor (FGFR)–AKT signaling and enhanced subsequent collagen maturation via the TGF-β/SMAD3 pathway. PRF increased lysyl oxidase activity and pyridinoline cross-link formation without altering total collagen content, indicating improved collagen quality. These findings identify PRF as a biologically sustained regenerative platform that coordinates temporally distinct signaling programs to promote cellular expansion and matrix maturation. Our results establish PRF as a promising therapeutic approach for improving structural integrity and functional recovery after Achilles tendon injury.

## Introduction

The Achilles tendon is the largest tendon in the human body and plays an essential role in ankle plantarflexion by connecting the calf muscles to the heel bone (1, 2). Achilles tendon rupture often results in long-term functional impairment, including reduced plantarflexion strength and impaired heel-rise performance, even after structural continuity of the tendon has been restored (3, 4). Pathological tendon elongation during healing is one of the factors most strongly associated with these persistent functional deficits. Excessive tendon elongation reduces the mechanical efficiency of the muscle–tendon unit, leading to decreased muscle strength and impaired motor function. Indeed, multiple clinical studies have demonstrated an association between the extent of tendon elongation and functional impairment following Achilles tendon rupture (5, 6). However, the repair processes following Achilles tendon rupture, particularly those underlying pathological tendon elongation, and the cellular and molecular mechanisms that determine its extent remain poorly understood (7, 8). Furthermore, no effective treatment has been established to specifically address pathological tendon elongation and the associated functional deficits following Achilles tendon rupture.

Biological therapies, including platelet-rich plasma (PRP), mesenchymal stem cell transplantation, and biomaterials, have received increasing attention as approaches to promote tissue regeneration (9). Among these, PRP has been widely applied in various clinical fields, including orthopaedics (10, 11). Despite encouraging preclinical findings, randomized controlled trials have failed to demonstrate clear clinical benefits of PRP in patients with acute Achilles tendon rupture or chronic Achilles tendinopathy (12–14). One possible explanation for this discrepancy between experimental findings and clinical outcomes is the limited duration of biological activity (15). Achilles tendon repair is a prolonged process (7, 8), and short-term biological stimulation alone may be insufficient to achieve functional recovery. Despite advances in the treatment of Achilles tendon rupture, no effective therapy has been established for persistent functional impairment following Achilles tendon rupture. Biomaterials capable of sustaining biological activity at the injury site may offer a means of addressing this limitation.

Platelet-rich fibrin (PRF) is a blood-derived biomaterial characterized by a three-dimensional fibrin network that incorporates platelets and associated bioactive molecules. Unlike conventional PRP preparations, the fibrin-based architecture of PRF may facilitate local retention and sustained release of bioactive factors (15), making it a particularly attractive candidate for supporting the prolonged process of tendon repair. PRP has been widely studied in the context of Achilles tendon healing, whereas relatively little is known about the effects of PRF in this setting (16, 17). In particular, it remains unclear whether PRF can attenuate pathological tendon elongation and restore mechanical and functional competence. Furthermore, the cellular and molecular mechanisms by which PRF may influence the distinct phases of tendon healing remain poorly understood.

Here, we hypothesized that sustained biological stimulation by PRF promotes functional Achilles tendon repair through the temporal coordination of early cellular proliferation and subsequent collagen matrix maturation. To test this hypothesis, we established a rat Achilles tendon injury model that reproducibly recapitulates persistent pathological tendon elongation and enables systematic assessment of histological repair, tendon geometry, mechanical properties, and locomotor function. Comparative screening of blood- and cell-derived biological preparations identified PRF as a biomaterial capable of maintaining prolonged tenocyte-stimulatory activity. Using complementary *in vitro*, *in vivo*, and transcriptomic approaches, we demonstrate that PRF attenuates persistent pathological tendon elongation and improves mechanical integrity and locomotor function without a detectable increase in total collagen content. Furthermore, we found that PRF-mediated tendon repair was associated with enhanced cellular proliferation during the early phase of healing, followed by increased lysyl oxidase (LOX)–associated collagen cross-linking and maturation during the intermediate phase. Collectively, our findings highlight the importance of collagen matrix maturation in functional tendon repair and provide a mechanistic rationale for developing sustained biological therapies aimed at restoring physiological tendon architecture and mechanical competence following Achilles tendon rupture.

## Results

### PRF provides sustained bioactivity and persists in vivo at Achilles tendon injury sites

To characterize the wound healing process following Achilles tendon rupture, we established a rat Achilles tendon injury model (**Figure 1A**). The larger tendon size in rats compared with mice facilitated detailed histological assessment of the injury site. Rather than performing conventional end-to-end repair, we deliberately generated a standardized 4-mm gap between the ruptured tendon ends, enabling precise histological identification of the injured region while reproducibly inducing pathological tendon elongation, as subsequently characterized in Figure 2.

**Figure 1.**
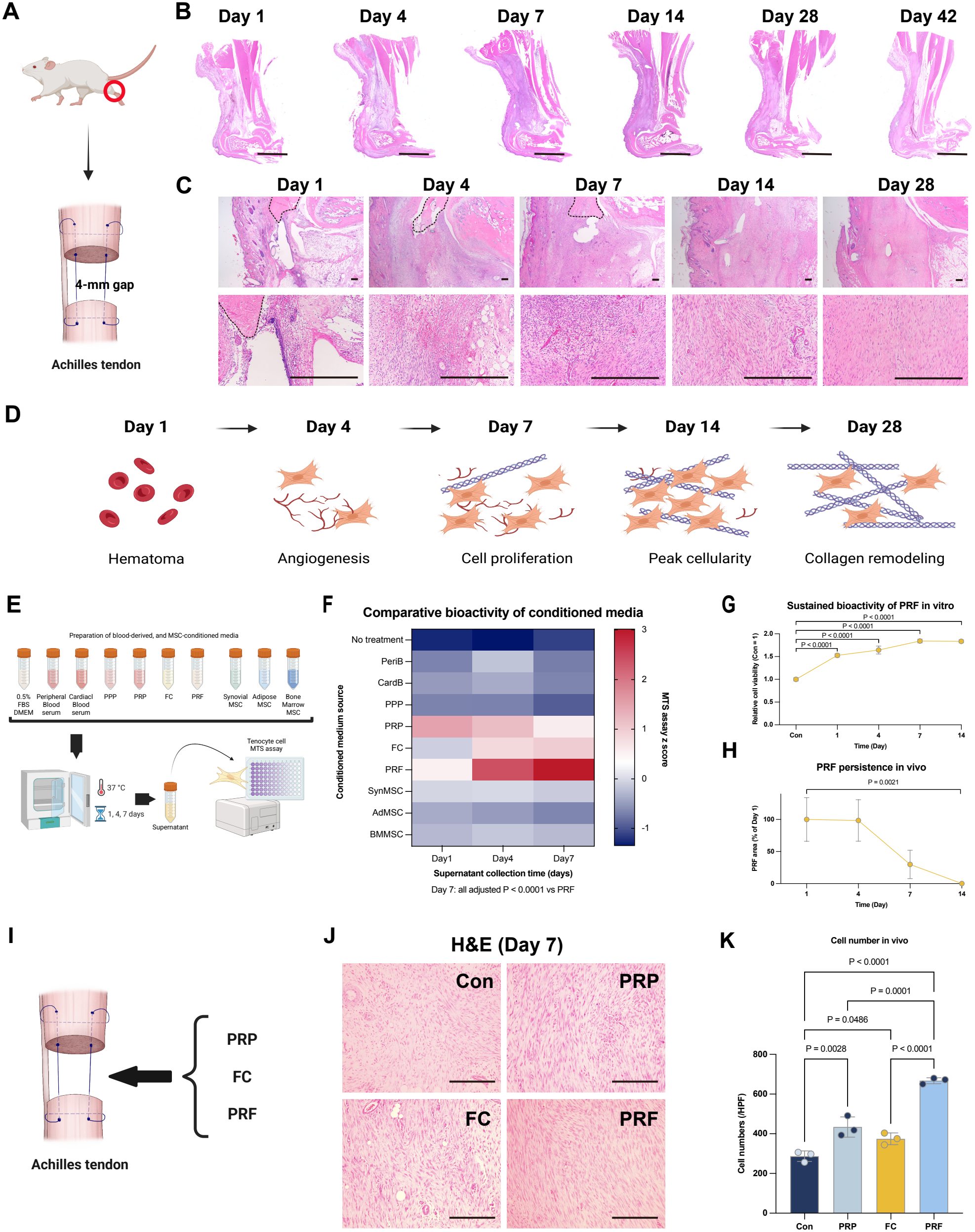
Bioactivity of blood-derived preparations and cellular responses in an Achilles tendon injury model. (A) Schematic illustration of the rat Achilles tendon injury and repair model, in which a 4-mm gap was maintained between the fully transected tendon ends during suture repair. (B, C) Representative longitudinal hematoxylin and eosin (H&E)-stained overview images (B) and images of the injury site (C) at the indicated postoperative times. Dotted lines in (C) outline the distal Achilles tendon stump. (D) Schematic illustration of histological changes during tendon repair. (E) Schematic illustration of screening conditioned media from blood-derived preparations and mesenchymal stem cells (MSCs). (F) Heatmap of MTS assay results in tenocytes after 24 h of exposure to conditioned media collected on days 1, 4, and 7. The indicated days refer to conditioned-medium collection times, not the duration of tenocyte exposure. (G) MTS assay results in tenocytes after 24 h of exposure to PRF-conditioned media collected on days 1, 4, 7, and 14 and applied at 10% (v/v). Values were normalized to the mean of tenocytes cultured without PRF-conditioned medium (Con), which was set to 1. (H) Residual PRF area at the Achilles tendon injury site following rupture. PRF area was normalized to the square of calcaneal length and expressed relative to the mean normalized value on day 1, set to 100%. (I) Schematic illustration of PRP, FC, or PRF delivery to the Achilles tendon injury site. (J, K) Representative H&E-stained images (J) and quantification of cell numbers per high-power field (HPF) (K) at the Achilles tendon injury site on postoperative day 7 in control and treatment groups. Quantitative data are presented as mean ± SD, except that (F) displays z-scores of group means. n = 5 independent animals per time point for (H); n = 8 independent samples per condition at each collection time for (F); n = 5 independent samples per group for (G); and n = 3 independent rats per group for (J) and (K). In (K), counts from five fields were averaged to obtain one value per animal, and each point represents one rat. Statistical analyses used one-way ANOVA followed by Dunnett’s multiple-comparisons test, with PRF as the reference group, for (F), and one-way ANOVA followed by Tukey’s multiple-comparisons test for (K). All nine day-7 comparisons with PRF in (F) yielded adjusted P < 0.0001. For (G), ordinary one-way ANOVA was followed by Dunnett’s multiple-comparisons test, with Con as the reference group; all four comparisons yielded adjusted P < 0.0001. For (H), the Kruskal–Wallis test was followed by Dunn’s multiple-comparisons test, with day 1 as the reference and the three comparisons treated as one family. Multiplicity-adjusted P values are reported. Scale bars: 5 mm (B), 500 µm (C), and 200 µm (J). Con, control (repair without material in vivo and no PRF-conditioned medium in vitro); PRF, platelet-rich fibrin; PRP, platelet-rich plasma; PPP, platelet-poor plasma; FC, fibrin clot; PeriB, peripheral blood serum; CardB, cardiac blood serum; SynMSC, synovial MSCs; AdMSC, adipose MSCs; BMMSC, bone marrow MSCs.

**Figure 2.**
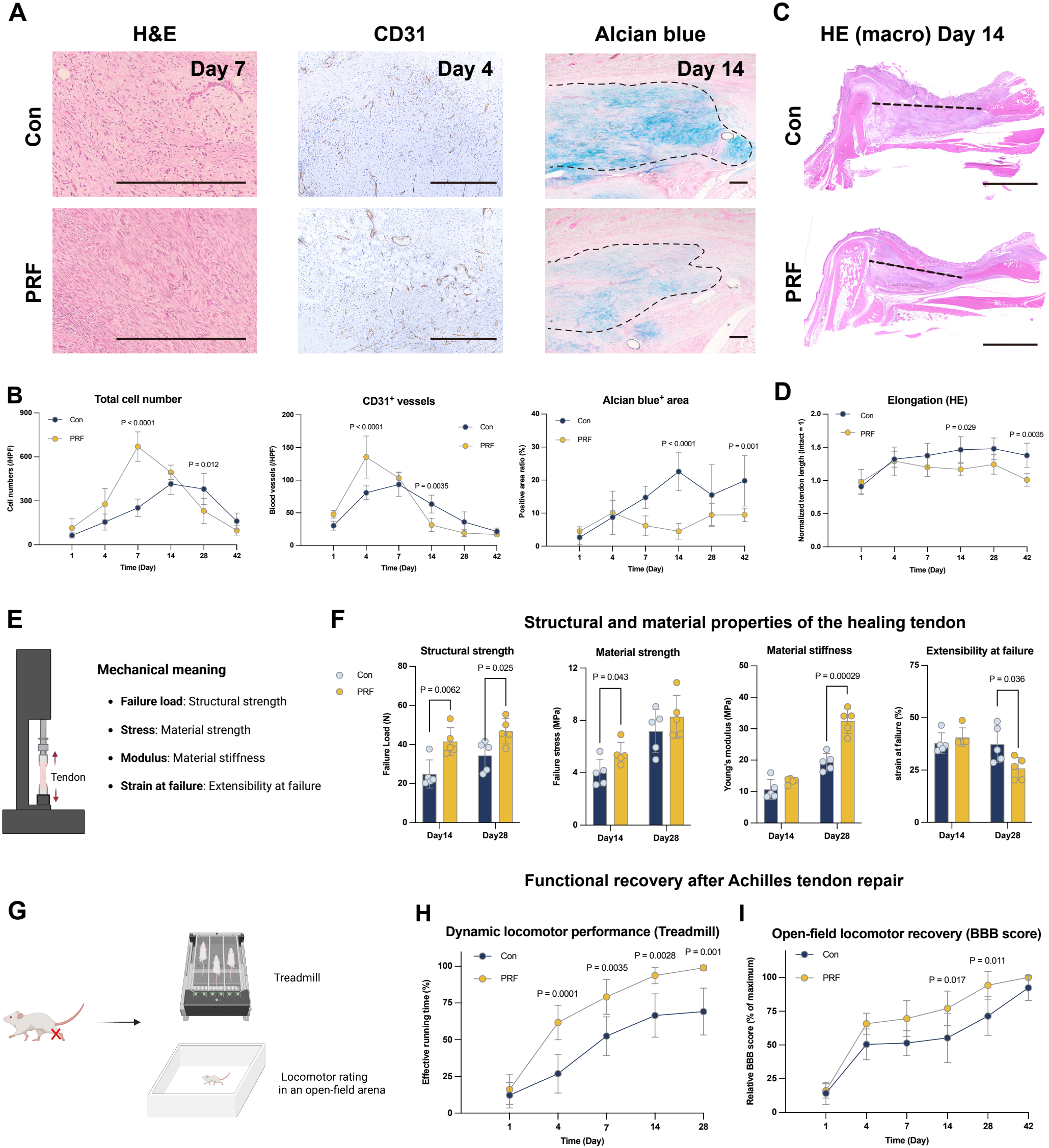
PRF accelerates structural, mechanical, and functional recovery after Achilles tendon injury. (A) Representative histological images of Achilles tendons from control (Con) and PRF-treated groups following rupture, showing H&E staining on postoperative day 7, CD31 immunostaining on day 4, and Alcian blue staining on day 14. (B) Quantification of total cell number per high-power field (HPF), CD31-positive vessels per HPF, and Alcian blue-positive area at the Achilles tendon injury site following rupture over time. The Alcian blue-positive area is expressed as a percentage of the region of interest (ROI) defined at the Achilles tendon injury site. (C) Representative whole-region H&E-stained sections on day 14. Dotted lines indicate the distance from the gastrocnemius musculotendinous junction to the calcaneal insertion used for tendon-length assessment. (D) Relative Achilles tendon length over time, normalized to the mean length of intact tendons, set to 1. (E) Schematic illustration of tensile testing and the measured parameters: failure load, failure stress, Young’s modulus, and strain at failure. (F) Mechanical properties on postoperative days 14 and 28, expressed as failure load (N), failure stress (MPa), Young’s modulus (MPa), and strain at failure (%). These parameters represent structural strength, material strength, material stiffness, and extensibility at failure, respectively. (G) Schematic illustration of treadmill testing and open-field locomotor assessment. (H) Effective treadmill running time, expressed as a percentage of the 180-s test duration at 20 m/min. (I) Basso, Beattie, and Bresnahan (BBB) locomotor score, expressed as a percentage of the maximum score of 21. Data are presented as mean ± SD. n = 5 independent animals per group per time point. For cell and vessel counting in (B), three fields per specimen were averaged to obtain one value per animal. Alcian blue-positive area and tendon length were measured within the designated whole-region ROI, with each animal contributing one value. Statistical analyses used ordinary two-way ANOVA followed by Šídák’s multiple-comparisons test for (B), (D), (H), and (I). Mechanical outcomes in (F) were compared between groups at each time point using separate unpaired, two-tailed Student’s t-tests without multiplicity correction. P values are shown for the indicated comparisons. Scale bars: 500 µm (A) and 5 mm (C).

Using this model, we first examined the temporal progression of Achilles tendon healing on postoperative days 1, 4, 7, 14, 28, and 42 (**Figure 1B**). Histological analysis revealed distinct temporal changes in cellular composition and tissue architecture throughout the healing process (**Figure 1C**), as schematically summarized in Figure 1D. The early phase was characterized by hemorrhage on days 1 and 4, followed by extensive vascularization on day 4–7. Tenocyte-like cells with abundant cytoplasm appeared around the injury site as early as day 4. These cells gradually acquired a spindle-shaped morphology, and became increasingly abundant on days 7 and 14. A extracellular matrix deposition became evident by day 14. Interestingly, inflammatory cells remained detectable even on day 14–28, indicating that the inflammatory response persisted beyond the early phase of healing. These observations delineate a prolonged and temporally coordinated healing process involving overlapping phases of inflammation, cellular expansion, and extracellular matrix deposition and remodeling (**Figure 1D**).

The pronounced accumulation of spindle-shaped tenocyte-like cells between days 7 and 14 identified a potentially important temporal window for therapeutic intervention. Given the prolonged healing process of Achilles tendon injuries, we hypothesized that biomaterials capable of providing sustained biological stimulation would be better suited to support tendon repair. To identify biologic materials with prolonged tenocyte-stimulatory activity, we systematically screened a range of blood- and cell-derived preparations using conditioned media collected at different time points ( **Figure 1E**) and evaluating their effects on primary tenocytes isolated from rat Achilles tendons (**Figure 1F**).

Although several preparations exhibited stimulatory effects on primary tenocytes, the magnitude and persistence of their activity differed considerably. Notably, PRP-conditioned medium showed strong stimulatory activity on day 1, which was markedly attenuated in conditioned medium collected on day 7 (**Figure 1F**). In contrast, PRF-conditioned medium maintained robust stimulatory activity on day 7 (**Figure 1F**) with activity remaining detectable even in conditioned medium collected on day 14, as assessed by the MTS assay (**Figure 1G**). These findings identify PRF as a biomaterial capable of maintaining prolonged tenocyte-stimulatory activity, extending into the period of active cellular accumulation and extracellular matrix deposition observed during tendon healing.

Given its fibrin-based gel form, we next investigated whether PRF could provide a persistent local biomaterial at the injury site following implantation *in vivo* (**Supplementary Figure 2C**). Histological analysis revealed that implanted PRF remained localized within the Achilles tendon injury site for at least 7 days (**Supplementary Figure 2D**). Quantitative analysis further demonstrated a progressive reduction in the area occupied by PRF over time, although residual PRF remained detectable on day 7 (**Figure 1H**). This temporal profile demonstrates that PRF persists locally during the early phase of tendon repair while undergoing gradual degradation or resorption. Based on the the *in vitro* screening results, we selected PRP, Fibrin Clot (FC), and PRF for further *in vivo* evaluation. We sought to determine whether the relatively brief release of growth factors from PRP was sufficient to promote tendon healing. We also examined whether FC, a fibrin scaffold with lower growth factor content, could produce effects comparable to those of PRF. To address these questions, we assessed how each of the three blood-derived biomaterials affected tenocyte-like cells in the injured tendon (**Figure 1I–K**). Among the three blood-derived biomaterials, PRF exhibited the most pronounced tenocyte-stimulatory effect, consistent with its sustained stimulatory activity observed *in vitro*.

Collectively, these findings establish two complementary properties of PRF relevant to tendon repair, which are sustained tenocyte-stimulatory activity in vitro and prolonged local retention at the injury site in vivo. The temporal alignment of PRF bioactivity with the period of active cellular accumulation during tendon healing, together with its enhanced cellular response in vivo, provides a biological rationale for its application as a therapeutic biomaterial for Achilles tendon repair.

### PRF attenuates pathological Achilles tendon elongation and improves mechanical integrity and functional recovery

We next investigated whether PRF treatment enhances structural and functional tendon repair *in vivo*. Histological analysis revealed that PRF treatment markedly increased cellularity at the injury site and promoted tissue remodeling during the early phase of tendon healing (**Figure 2A**). Quantitative analysis showed a significant increase in total cell number in PRF-treated tendons, which peaked on day 7 (**Figure 2B**). PRF also enhanced early neovascularization, as indicated by an increased number of CD31-positive vessels on day 4 (**Figure 2B**). In addition, Alcian blue staining revealed reduced accumulation of glycosaminoglycan-rich mucoid matrix in PRF-treated tendons, indicating attenuated mucoid degeneration (**Figure 2A and 2B**). Together, these findings indicate that PRF enhances the early cellular and vascular responses to tendon injury while attenuating pathological matrix alterations during healing.

We next examined whether these histological improvements were accompanied by changes in tendon length, as pathological tendon elongation represents a major structural contributor to functional impairment following tendon rupture. Despite the deliberate 4-mm gap created at surgery, the Achilles tendon length in the control group was comparable to that of uninjured tendons on postoperative day 1 (**Figure 2D**). However, control tendons rapidly elongated to approximately 1.3 times of their normal length by day 4, reaching approximately 1.5 times their normal length on days 14 and 28, and remaining elongated throughout the observation period (**Figure 2D**). These findings suggest that pathological tendon elongation develops within the first few days after injury and persists throughout subsequent healing. Notably, PRF-treated tendons also exhibited a comparable degree of initial elongation on day 4, reaching approximately 1.3 times of their normal length. In contrast to control tendons, however, their length decreased during the subsequent healing period, approaching that of uninjured tendons by day 42 (**Figure 2D**). These results demonstrate that PRF attenuates persistent pathological tendon elongation following Achilles tendon injury.

Given the established clinical association between pathological Achilles tendon elongation and impaired functional outcomes (5, 6), we next evaluated the mechanical properties of injured Achilles tendons and locomotor function in rats. Biomechanical testing of tendons harvested on postoperative days 14 and 28 demonstrated improved structural and material properties following PRF treatment (**Figure 2E and 2F**). Specifically, PRF significantly increased failure load on both days 14 and 28, demonstrating an enhanced load-bearing capacity of the healing tendon. PRF treatment also significantly increased failure stress on day 14, and Young’s modulus on day 28, indicating improvements in intrinsic tensile strength and material stiffness, respectively. Furthermore, PRF-treated tendons exhibited significantly reduced strain at failure on day 28 compared with controls (**Figure 2F**). These biomechanical findings demonstrate that PRF-mediated tendon repair is characterized by greater mechanical strength and stiffness, rather than merely a reduction in tendon length.

To determine whether these structural and biomechanical improvements translated into functional benefits, we subsequently assessed locomotor performance using complementary behavioral measures. Treadmill-based gait analysis showed a marked increase in effective running time in PRF-treated animals during the recovery period (**Figure 2G and 2H**). In addition, functional assessment using the Basso, Beattie, and Bresnahan (BBB) locomotor score revealed modest but statistically significant improvements in spontaneous hindlimb locomotor function in the PRF group (**Figure 2I**).

Collectively, these results demonstrate that the beneficial effects of PRF extend beyond histological repair to the restoration of tendon geometry, mechanical integrity, and locomotor function. Importantly, the progressive normalization of tendon length, together with enhanced load-bearing capacity and improved functional performance, highlights the therapeutic potential of PRF in addressing persistent pathological tendon elongation, a clinically relevant consequence of Achilles tendon rupture.

### PRF promotes tenocyte proliferation through FGFR–AKT signaling

Our findings suggested that PRF promotes Achilles tendon repair by enhancing cellular responses at the injury site. To investigate the direct effects of PRF on tenocytes, we performed in vitro experiments using primary tenocytes isolated from rat Achilles tendons (**Figure 3A**). PRF treatment significantly increased tenocyte number (**Figure 3B**), accompanied by an increase in viable cell number, as estimated using the MTS assay (**Figure 3C**). Immunofluorescence staining further revealed a marked increase in the proportion of Ki-67-positive tenocytes following PRF treatment (**Figure 3D**), demonstrating that PRF directly promotes tenocyte proliferation, providing a potential cellular basis for the enhanced cellularity observed in PRF-treated tendons *in vivo*.

**Figure 3.**
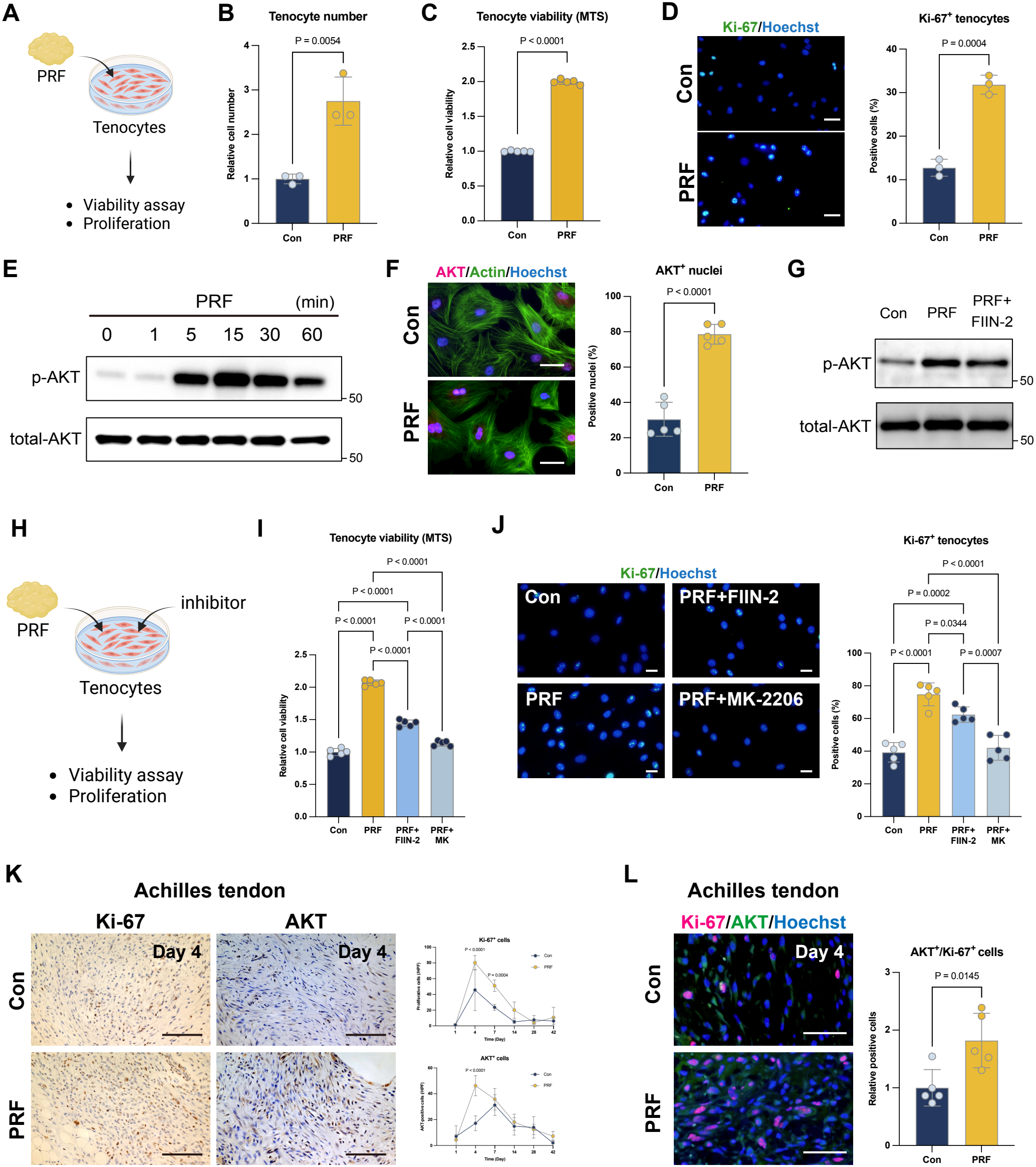
PRF promotes tenocyte proliferation through AKT signaling, with a contribution from FGFR. (A) Schematic illustration of the in vitro assessment of PRF-induced tenocyte proliferation. (B) Relative cell number determined by counting Hoechst-stained nuclei and normalized to the control mean, set to 1. (C) Relative cell viability assessed by the MTS assay and expressed relative to the control mean, set to 1. (D) Representative Ki-67 immunofluorescence images and the percentage of Ki-67-positive nuclei. Ki-67, green; Hoechst, blue. (E) Representative immunoblots of phosphorylated AKT (p-AKT) and total AKT at 0, 1, 5, 15, 30, and 60 min after PRF stimulation. (F) Representative AKT immunofluorescence images and the percentage of cells showing nuclear AKT localization. AKT, magenta; actin, green; Hoechst, blue. (G) Representative immunoblots showing the effect of the pan-FGFR inhibitor (FIIN-2) on PRF-induced AKT phosphorylation. (H) Schematic illustration of the experimental design for inhibitor treatment. (I, J) MTS assay results (I) and representative Ki-67 immunofluorescence images and quantification (J) following treatment with PRF-conditioned medium in the presence or absence of the pan-FGFR inhibitor (FIIN-2) or the AKT inhibitor (MK-2206). Tenocytes were pretreated with the pan-FGFR inhibitor (FIIN-2) or the AKT inhibitor (MK-2206) for 1 h before the addition of PRF-conditioned medium. Inhibitor-treated groups received PRF-conditioned medium in the presence of the respective inhibitor. MTS values were normalized to the control mean (set to 1), and Ki-67-positive cells were expressed as a percentage of total nuclei. (K) Representative immunohistochemical staining for Ki-67 and AKT on postoperative day 4, with quantification of Ki-67-positive and AKT-positive cells over time. (L) Representative double immunofluorescence images on postoperative day 4 and quantification of AKT/Ki-67 double-positive cells, normalized to the control mean (set to 1). Ki-67, magenta; AKT, green; Hoechst, blue. Data are presented as mean ± SD. For (B), (C), (D), (I), and (J), data from one of three independent experiments are shown, with n = 3 independently treated samples per group for (B) and (D), and n = 5 per group for (C), (I), and (J). For (F), n = 5 independently treated samples per group in the experiment shown. Representative immunoblots are shown in (E) and (G). For (K), n = 5 independent animals per group per time point; for (L), n = 5 independent animals per group. For image-based quantification, measurements from three fields were averaged to obtain one value per sample or animal. Statistical analyses used unpaired, two-tailed Student’s t-tests for (B), (C), (D), and (F); one-way ANOVA followed by Tukey’s multiple-comparisons test for (I) and (J); ordinary two-way ANOVA followed by Šídák’s multiple-comparisons test for (K); and an unpaired, two-tailed Welch’s t-test for (L). Scale bars: 50 µm (D, F, J) and 200 µm (K, L).

We next investigated the signaling mechanisms underlying this PRF-induced tenocyte proliferation. PRF stimulation rapidly induced AKT phosphorylation in primary tenocytes ( **Figure 3E**), accompanied by a marked increase in the proportion of cells exhibiting nuclear AKT localization (**Figure 3F**). These findings indicate that PRF induces rapid AKT activation and alters its subcellular distribution in tenocytes. Given that PRF contains fibroblast growth factor 2 (FGF2) (18), we examined whether FGFR signaling contributes to PRF-induced AKT activation. Pharmacological inhibition of FGFR using the pan-FGFR inhibitor (FIIN-2) partially suppressed PRF-induced AKT phosphorylation ( **Figure 3G**), suggesting that FGFR signaling contributes to AKT activation in response to PRF. To determine whether FGFR–AKT signaling is required for PRF-induced tenocyte proliferation, we treated primary tenocytes with PRF in the presence of either FIIN-2 or the allosteric AKT inhibitor MK-2206 (**Figure 3H**). Whereas FGFR inhibition partially attenuated the PRF-induced increase in viable cell number, AKT inhibition completely abolished this response, as assessed using the MTS assay (**Figure 3I**). Consistent with these findings, both FGFR and AKT inhibition suppressed PRF-induced tenocyte proliferation (**Figure 3J**). These findings suggest that AKT serves as a convergence point for proliferative signals elicited by PRF in tenocytes.

Finally, we investigated whether PRF enhancing AKT-associated cell proliferation observed *in vitro* was also evident during tendon healing *in vivo* using the rat Achilles tendon rupture model. Immunohistochemical analysis revealed increased numbers of both Ki-67-positive and AKT-positive cells at the injury site following PRF treatment, particularly on postoperative day 4 (**Figure 3K**). Immunofluorescence staining further demonstrated a significant increase in AKT⁺/Ki-67⁺ double-positive cells in the PRF-treated tendons compared with controls (**Figure 3L**). The early accumulation of these double-positive cells was temporally consistent with the subsequent increase in cellularity observed in PRF-treated tendons (**Figure 2B**), linking the in vitro proliferative response to the cellular changes associated with tendon repair in vivo.

Together, these findings identify AKT signaling as a critical mediator of PRF-induced tenocyte proliferation, with FGFR signaling contributing to its upstream activation. The convergence of biochemical, pharmacological, and histological evidence supports a mechanistic model in which PRF enhances the early proliferative response at the tendon injury site, potentially establishing a cellular foundation for subsequent tissue remodeling and functional recovery.

### PRF promotes collagen maturation through enhanced LOX activity without altering collagen content

Although PRF promoted tenocyte proliferation and improved the mechanical properties of healing tendons, the mechanisms underlying these biomechanical improvements remain unclear. Given that collagen is the principal load-bearing component of tendons, we first investigated whether PRF increases collagen production in injured Achilles tendons. Surprisingly, immunoblot analysis revealed no significant differences in type I or type III collagen protein levels between PRF-treated and control tendons on postoperative days 14 and 28 (**Figure 4A and 4B**). Consistent with these findings, immunohistochemical assessment of hydroxyproline showed no significant difference in the hydroxyproline-positive area between the two groups (**Figure 4C**). These results suggest that the improved mechanical properties of PRF-treated tendons are not primarily attributable to increased collagen content.

**Figure 4.**
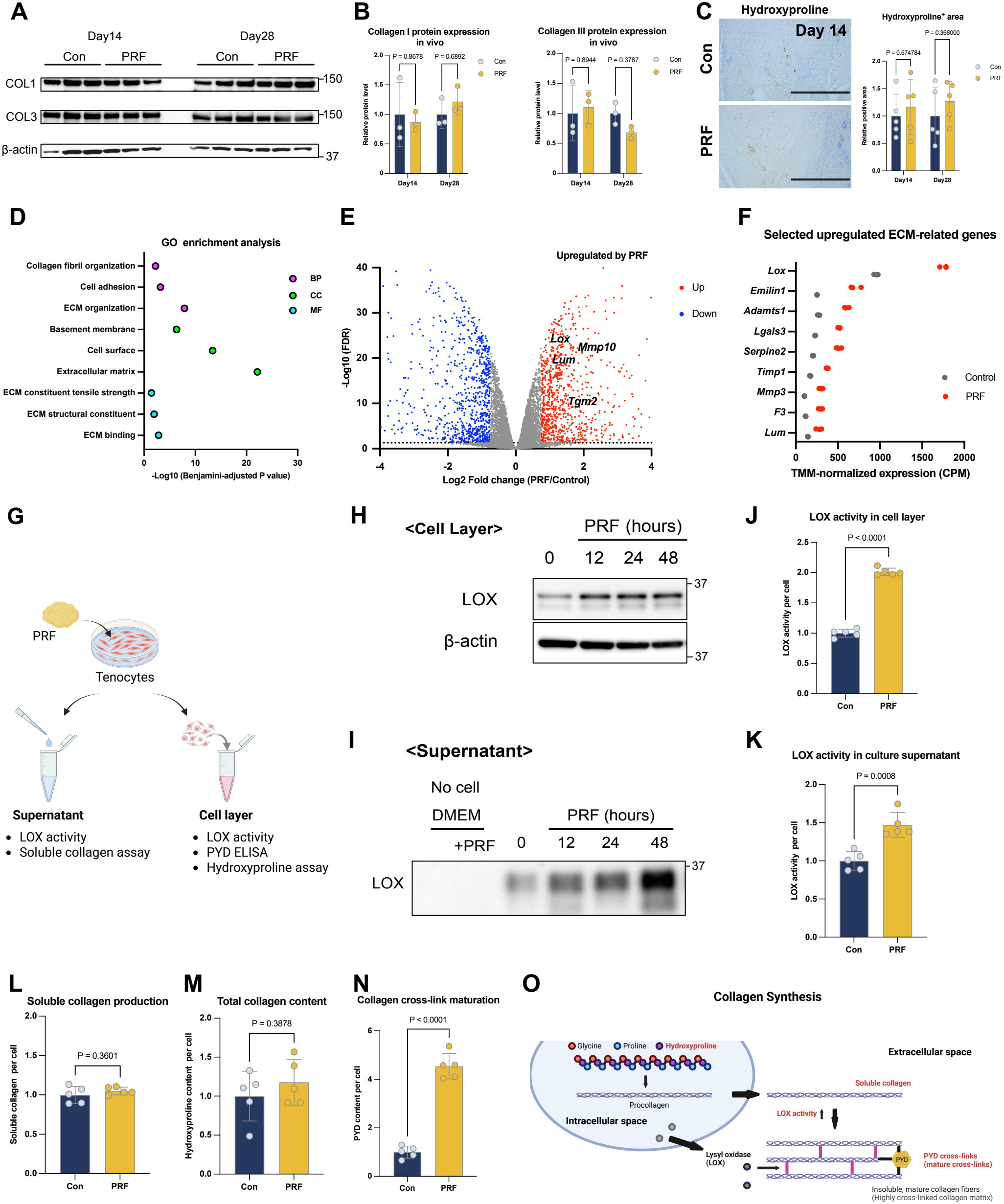
PRF enhances collagen maturation by upregulating LOX without increasing collagen abundance. (A) Representative immunoblots of collagen type I (COL1) and type III (COL3) in injured Achilles tendon tissues on postoperative days 14 and 28. (B) Quantification of COL1 and COL3 band intensities normalized to β-actin and expressed relative to the corresponding control mean, set to 1. (C) Representative hydroxyproline immunohistochemistry on day 14 and quantification on days 14 and 28. Hydroxyproline-positive area was measured as a fraction of the repair-region ROI and expressed relative to the corresponding control mean, set to 1. (D–F) Bulk RNA-sequencing analysis of tenocytes treated with PRF-conditioned medium for 24 h. (D) Selected Gene Ontology (GO) terms enriched among all 1,717 differentially expressed genes (DEGs), including both upregulated and downregulated genes. Points show −log₁₀ Benjamini-adjusted P values, and colors indicate biological process (BP), cellular component (CC), and molecular function (MF) categories. (E) Volcano plot of differential gene expression. DEGs were defined by an absolute log₂ fold change > 0.75 and a Benjamini–Hochberg false discovery rate < 0.05. Red and blue indicate upregulated and downregulated DEGs, respectively; gray indicates other genes. (F) Expression levels of nine selected upregulated extracellular matrix (ECM)-related genes in individual samples. Gray, Con; red, PRF. (G) Schematic illustration of the collection of cell-layer fractions and culture supernatants to assess LOX expression and activity. (H, I) Representative immunoblots showing LOX expression over time in cell-layer fractions (H) and culture supernatants (I). β-actin was used as a loading control for cell-layer fractions; equal volumes were loaded for culture supernatants. Cell-free medium was included as a control in (I). (J, K) LOX activity in cell-layer fractions (J) and culture supernatants (K). (L) Soluble collagen levels in culture supernatants. (M, N) Hydroxyproline (M) and PYD (N) levels in cell-layer fractions. Measurements in (J–N) were performed after 72 h of treatment, normalized to cell number, and expressed relative to the control mean, set to 1. (O) Schematic illustration of collagen synthesis and LOX-mediated cross-link formation. Data are presented as mean ± SD. n = 3 independent animals per group per time point for (A) and (B); n = 5 independent animals per group per time point for (C); and n = 3 independent samples per group for (D–F). In (C), one whole-region measurement was obtained per animal. Representative immunoblots from one of three independent experiments are shown in (H) and (I). For (J–N), data from one of three independent experiments are shown, with n = 5 independently treated samples per group. Statistical analyses used ordinary two-way ANOVA followed by Šídák’s multiple-comparisons test for (B), separate unpaired, two-tailed Student’s t-tests at each time point without multiplicity correction for (C), and unpaired, two-tailed Student’s t-tests for (J–N). Differential expression in (E) was assessed using edgeR quasi-likelihood F-tests with Benjamini–Hochberg correction. Scale bar: 2 mm (C).

To identify the molecular mechanisms underlying these effects, we performed bulk RNA sequencing of primary tenocytes following PRF treatment (**Figure 4D–F**). Gene Ontology (GO) enrichment analysis revealed that differentially expressed genes (DEGs) revealed prominent enrichment of extracellular matrix-associated terms. Within the cellular component (CC) category, enriched terms included basement membrane, cell surface, and extracellular matrix. Furthermore, the molecular function (MF) category was characterized by enrichment of extracellular matrix structural constituent, extracellular matrix binding, and, notably, extracellular matrix structural constituent conferring tensile strength (Figure 4D). These transcriptional changes implicated extracellular matrix organization and mechanical specialization as prominent features of the tenocyte response to PRF. Consistent with this enrichment profile, PRF treatment upregulated multiple extracellular matrix (ECM)-related genes (**Figure 4E and 4F**). Among these genes, *Lox*, emerged as a particularly compelling candidate because of its established role in initiating covalent collagen cross-link formation, a fundamental determinant of collagen matrix stability and mechanical integrity (19, 20).

To determine whether the transcriptional upregulation of *Lox* was accompanied by corresponding changes in protein abundance and enzymatic function, we assessed LOX protein levels and activity in both the cell-associated and extracellular fractions of PRF-treated tenocyte cultures (**Figure 4G**). PRF treatment markedly increased LOX protein levels in both the cell layer and culture supernatant (**Figure 4H and 4I**). Consistent with these findings, LOX enzymatic activity was significantly enhanced in both fractions following PRF treatment (**Figure 4J and 4K**), demonstrating that PRF not only increases LOX protein abundance but also enhances functional enzymatic activity associated with extracellular matrix maturation. Finally, we investigated whether PRF promotes collagen cross-link maturation. Consistent with our *in vivo* observations, PRF treatment did not significantly alter soluble collagen levels (**Figure 4L**) or total collagen content, as assessed by a hydroxyproline quantification (**Figure 4M**). In contrast, PRF significantly increased pyridinoline (PYD), a mature collagen cross-link that contributes to the mechanical stability of collagen fibrils (**Figure 4N**). The selective increase in mature collagen cross-links in the absence of detectable changes in overall collagen content indicates that PRF preferentially promotes collagen matrix maturation rather than net collagen accumulation. Together, these findings suggest that PRF enhances collagen maturation, characterized by transcriptional upregulation of *Lox*, increased LOX protein abundance and enzymatic activity, and enhanced formation of mature collagen cross-links (**Figure 4O**). This coordinated enhancement of collagen matrix maturation provides a plausible molecular basis for the improved tensile strength and stiffness observed in PRF-treated tendons, despite the absence of detectable increases in collagen content.

### PRF promotes LOX expression and collagen cross-link maturation through TGF-βR–SMAD3 signaling

Having identified enhanced LOX expression and enzymatic activity as prominent features of PRF-induced collagen matrix maturation, we next sought to elucidate the upstream signaling mechanisms governing this response. Given the established role of transforming growth factor-β (TGF-β) signaling in extracellular matrix remodeling, we examined whether PRF activates the canonical TGF-β receptor (TGF-βR)–SMAD3 signaling pathway in primary tenocytes. PRF stimulation increased SMAD3 phosphorylation and promoted its nuclear translocation in tenocytes (**Figure 5A and 5B**), indicating activation of canonical SMAD3 signaling. Pharmacological inhibition of TGF-βR signaling suppressed PRF-induced SMAD3 activation (**Figure 5C**), establishing TGF-βR signaling as an upstream mediator of SMAD3 activation in response to PRF.

**Figure 5.**
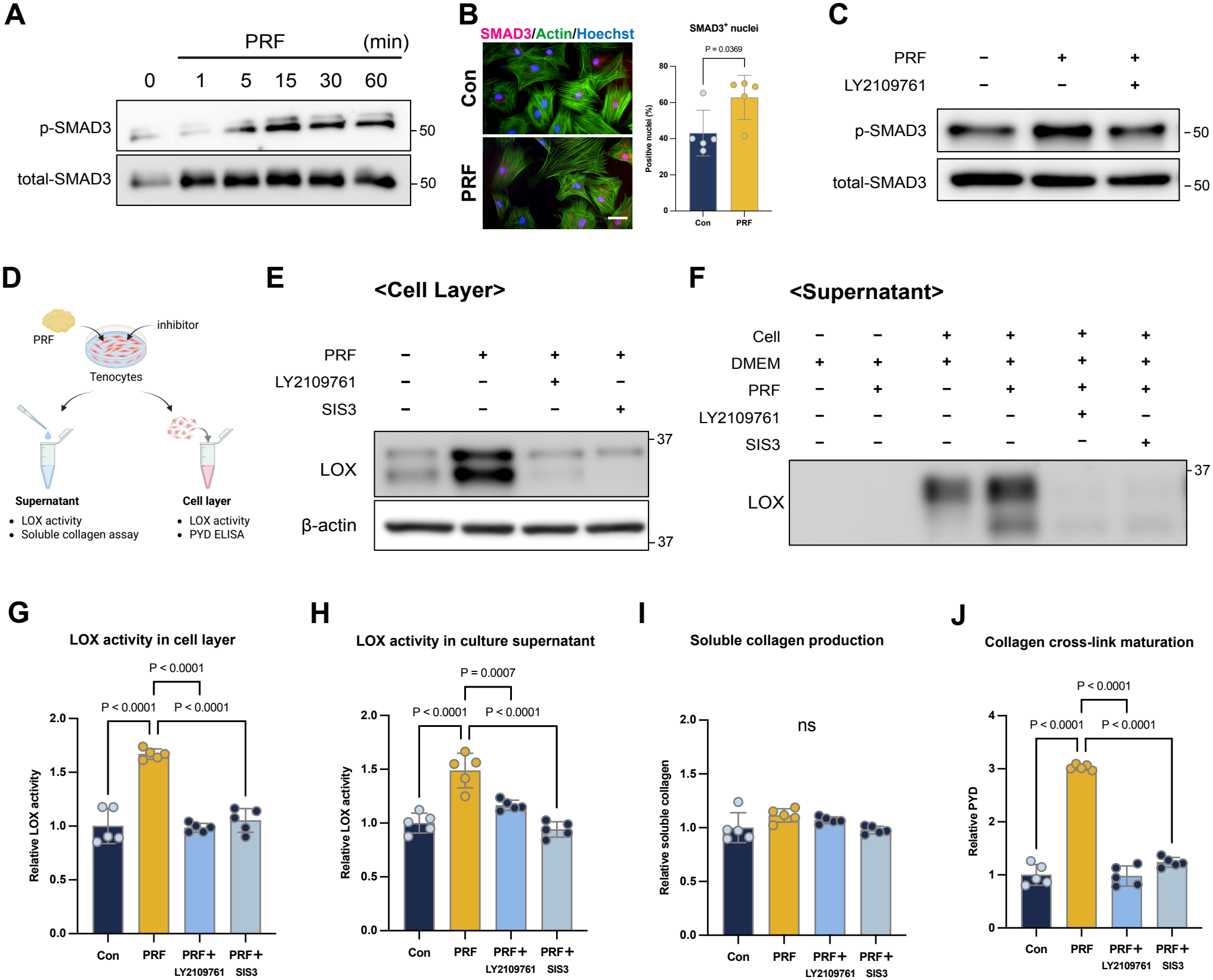
PRF activates LOX expression through TGF-β receptor/SMAD3 signaling. (A) Representative immunoblots of phosphorylated SMAD3 (p-SMAD3) and total SMAD3 at 0, 1, 5, 15, 30, and 60 min after PRF stimulation. (B) Representative SMAD3 immunofluorescence images and the percentage of cells showing nuclear SMAD3 localization. SMAD3, magenta; actin, green; Hoechst, blue. (C) Representative immunoblots showing inhibition of PRF-induced SMAD3 phosphorylation by the TGF-β receptor inhibitor (LY2109761). (D) Schematic illustration of inhibitor treatment. (E, F) Representative LOX immunoblots in cell-layer fractions (E) and culture supernatants (F) following treatment with PRF-conditioned medium in the presence or absence of the TGF-β receptor inhibitor (LY2109761) or the SMAD3 inhibitor (SIS3). β-actin was used as a loading control for cell-layer fractions; equal volumes were loaded for culture supernatants. Cell-free DMEM with and without PRF served as controls in (F). (G, H) LOX enzymatic activity in cell-layer fractions (G) and culture supernatants (H) following treatment with PRF-conditioned medium in the presence or absence of the TGF-β receptor inhibitor (LY2109761) or the SMAD3 inhibitor (SIS3). (I, J) Soluble collagen levels in culture supernatants (I) and PYD levels in cell-layer fractions (J) following treatment with PRF-conditioned medium in the presence or absence of the TGF-β receptor inhibitor (LY2109761) or the SMAD3 inhibitor (SIS3). Data are presented as mean ± SD. Representative immunoblots are shown in (A), (C), (E), and (F). For (B), n = 5 independently treated samples per group in the experiment shown; three fields per sample were averaged to obtain one value per sample. For (G–J), data from one of three independent experiments are shown, with n = 5 independently treated samples per group. Statistical analyses used an unpaired, two-tailed Student’s t-test for (B) and one-way ANOVA followed by Tukey’s multiple-comparisons test for (G–J). Scale bar: 50 µm (B).

To determine whether activation of the TGF-βR–SMAD3 pathway functionally contributes to PRF-induced LOX upregulation, we treated primary tenocytes with PRF in the presence of either the TGF-βR inhibitor LY2109761 or the SMAD3 inhibitor SIS3 (**Figure 5D**). Whereas PRF markedly increased LOX protein abundance in both cell lysates and culture supernatants, inhibition of either TGF-βR or SMAD3 significantly attenuated these increases (**Figure 5E and 5F**). Importantly, PRF-induced LOX enzymatic activity was also significantly reduced by both inhibitors (**Figure 5G and 5H**). We next investigated whether inhibition of this signaling pathway compromises PRF-induced collagen cross-link maturation. Consistent with our previous findings, PRF treatment did not significantly alter soluble collagen levels (**Figure 5I**), but markedly increased pyridinoline (PYD) collagen cross-link levels (**Figure 5J**). Notably, inhibition of either TGF-βR or SMAD3 significantly suppressed PRF-induced PYD accumulation (**Figure 5J**). The coordinated suppression of LOX protein abundance, enzymatic activity, and mature collagen cross-link formation following pathway inhibition supports a mechanistic link between TGF-βR–SMAD3 activation and PRF-mediated collagen matrix maturation.

### Single-cell transcriptomic analysis identifies a *Lox*-high tenocyte state associated with TGF-β/SMAD3 signaling and collagen maturation during Achilles tendon healing

Having established a mechanistic relationship between TGF-βR–SMAD3 signaling, LOX expression, and collagen cross-link maturation in primary tenocytes, we next investigated whether a corresponding transcriptional program emerges during tendon healing *in vivo.* To this end, first analyzed publicly available single-cell RNA sequencing (scRNA-seq) data from mouse Achilles tendons collected 14 days after punch injury or sham surgery (GSA CRA020509) (21). Re-clustering of mesenchymal cells identified distinct cellular populations, including CD26⁺ tendon stem/progenitor cells (TSPCs), *Apoe*-expressing progenitor-like cells, tenocytes, and chondrocyte/tenocyte-like cells (**Figure 6A; Supplementary Figure 5A**). Notably, tenocytes constituted a substantially larger proportion of the mesenchymal cells in injured tendons than in sham tendons (55.9% vs. 7.6%), indicating a pronounced shift in mesenchymal cellular composition during tendon healing (**Figure 6B**). We examined the cellular distribution of *Lox* expression within the mesenchymal compartment. The spatial distribution of *Lox* expression within the single-cell embedding substantially overlapped with that of the tenocyte markers *Scx* and *Tnmd* (**Figure 6C**). In injured tenocytes, 91.7% of *Lox*-expressing cells expressed either *Scx* or *Tnmd*. Conversely, *Lox* was detected in 91.4% of *Scx*⁺ or *Tnmd*⁺ cells compared with 58.1% of tenocytes expressing neither marker (**Supplementary Figure 5B**). Both expression level of *Lox* and the proportion of *Lox*-expressing tenocytes were higher in injured than in sham tendons (87.2% vs. 69.9% for the proportion of expressing cells). Importantly, the difference persisted after equalizing sequencing depth by down-sampling to 2,000 unique molecular identifiers (UMIs) per cell (63.5% vs. 44.0%) (**Figure 6D; Supplementary Figure 5C**). Although, *Lox* expression was not restricted to tenocytes, with detectable expression also observed in CD26⁺ TSPCs and *Apoe*-expressing progenitor-like cells, its expression was comparatively higher in tenocytes (**Supplementary Figure 5D**). These findings identify tenocytes as a prominent *Lox*-expressing mesenchymal population during tendon healing.

**Figure 6.**
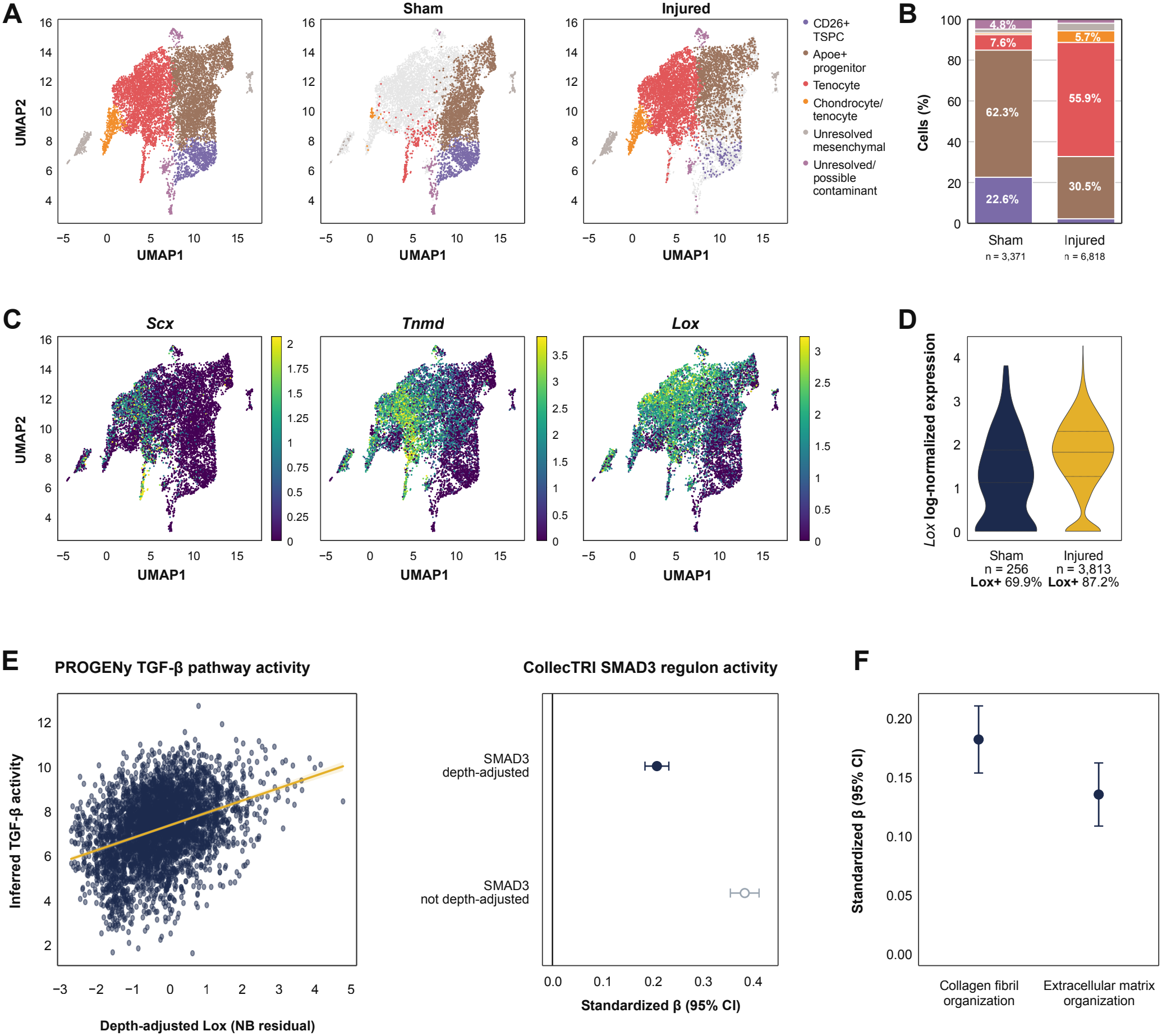
*Lox* expression in mesenchymal cells of the healing mouse Achilles tendon and its association with TGF-β/SMAD3 activity and collagen maturation programs. (A) UMAP of mesenchymal cells (n = 10,189) colored by cell type (left) and split by condition (middle, sham; right, injured). Unresolved clusters were not analyzed further. (B) Cell-type composition in each condition. (C) *Scx*, *Tnmd* and *Lox* expression on the UMAP. (D) *Lox* expression in tenocytes from sham (navy; n = 256) and injured (gold; n = 3,813) tendons. The percentages of *Lox*-detected cells are indicated below the violins. (E) PROGENy TGF-β pathway activity plotted against depth-adjusted *Lox* (negative binomial deviance residual; left), and standardized β (95% CI) for the association of CollecTRI SMAD3 regulon activity with depth-adjusted *Lox*, with (filled) or without (open) adjustment for sequencing depth and mitochondrial fraction (right). (F) Standardized β (95% CI) for the associations of depth-adjusted *Lox* with UCell scores for GO collagen fibril organization and extracellular matrix organization. Violins show the median and quartiles. Analyses in (E) and (F) were performed in injured tenocytes (P1; n = 3,813). Each condition is represented by a single library; associations and confidence intervals are cell-level, and comparisons between conditions are descriptive.

We next examined whether elevated *Lox* expression was associated with a TGF-β/SMAD3-responsive transcriptional state in injured tenocytes. Because SMAD3 activity is regulated by post-translational modifications, including phosphorylation, we inferred pathway activity from downstream target gene expression rather than from *Smad3* mRNA levels. To minimize bias arising from differences in sequencing depth, we used residuals from a negative binomial model as a depth-adjusted measure of *Lox* expression (**Supplementary Figure 6A**). In injured tenocytes, depth-adjusted *Lox* expression was positively associated with TGF-β pathway activity inferred using PROGENy (standardized β = 0.22, 95% CI 0.19–0.24) (**Figure 6E, left**) (22). Consistent with this continuous association, tenocytes in the highest quartile of *Lox* residuals exhibited substantially higher inferred TGF-β pathway activity than those in the lowest quartile (**Supplementary Figure 6B**). An independent transcription factor-based analysis using CollecTRI further revealed a positive association between *Lox* expression and inferred SMAD3 regulon activity (β = 0.21) (**Figure 6E, right; Supplementary Table S3**) (23). These associations remained robust across multiple analyses, including adjustments for sequencing depth and mitochondrial transcript fraction, as well as correction for ambient RNA correction (**Supplementary Table S3**). The convergence of pathway- and regulon-based analyses supports a robust association between elevated *Lox* expression and a TGF-β/SMAD3-responsive transcriptional state in tenocytes during tendon healing. Tenocytes with higher depth-adjusted *Lox* expression also showed higher activity scores for both collagen fibril organization and extracellular matrix organizations (β = 0.18 and 0.13, respectively) (**Figure 6F; Supplementary Figure 6C**). Gene set enrichment analysis (GSEA) independently confirmed the enrichment of these biological programs among *Lox*-associated genes (normalized enrichment scores (NES) = 2.48 and 2.16, respectively; FDR < 0.001) (**Supplementary Table S4**). Furthermore, cell-specific co-expression analysis using CS-CORE revealed positive associations between *Lox* and the major structural collagen genes *Col1a1*, *Col1a2* and *Col3a1* (CS-CORE estimates 0.17, 0.18 and 0.20, respectively) (**Supplementary Figure 6D**). After structural collagen genes were excluded from the gene sets, the association with collagen fibril organization was unchanged (β = 0.18), whereas the association with extracellular matrix organization was attenuated but remained positive (β = 0.09). Moreover, leading-edge analysis identified multiple genes involved in collagen biosynthesis and maturation, including collagen folding (*Serpinh1*), post-translational modification (*P3h4* and *Plod3*), extracellular procollagen processing (*Bmp1*), and collagen cross-linking (*Loxl1* and *Loxl2*) (**Supplementary Table S4**). Together, these findings indicate that *Lox* expression is highest in tenocytes and is more frequent in injured tendons, although it is not restricted to this cell population. Furthermore, *Lox*-high tenocytes exhibit transcriptional signatures associated with TGF-β/SMAD3 signaling and collagen maturation, suggesting that *Lox* may contribute to collagen maturation by tenocytes during Achilles tendon repair.

### PRF enhances LOX activity and collagen matrix maturation during Achilles tendon healing *in vivo*

Having identified a *Lox*-high tenocyte state associated with TGF-β/SMAD3 signaling and collagen maturation during tendon healing, we next sought to determine whether the molecular mechanisms identified *in vitro* were recapitulated at the protein and functional levels *in vivo*. Immunohistochemical analysis revealed the presence of both SMAD3-positive and LOX-positive cells within the healing tendon tissue, with PRF treatment increasing the numbers of these cells, particularly on postoperative day 14 (**Figure 7A and 7B**). Consistent with these findings, immunofluorescence analysis demonstrated a significant increase in the number of SMAD3⁺/LOX⁺ double-positive cells in the PRF-treated tendons compared with controls (**Figure 7C and 7D**). Notably, the accumulation of SMAD3⁺/LOX⁺ cells during this phase of healing followed the early proliferative response observed in PRF-treated tendons (**Figure 2 and 3**). These observations suggest that PRF enhances SMAD3-associated LOX expression during the subsequent phase of extracellular matrix deposition and remodeling, providing in vivo evidence consistent with the molecular mechanism identified in primary tenocytes.

**Figure 7.**
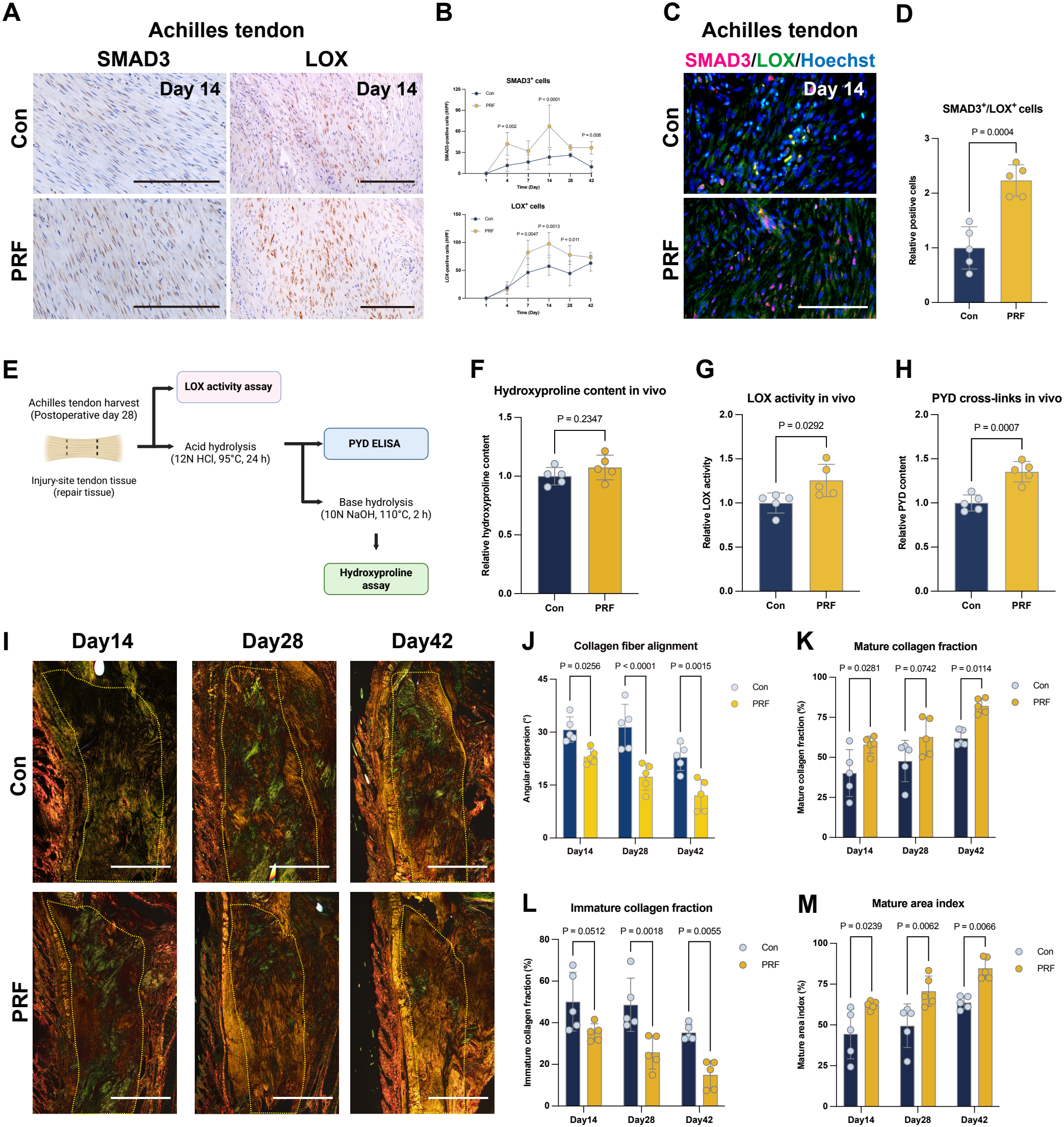
PRF increases LOX activity and promotes collagen cross-link maturation and fiber alignment during Achilles tendon repair in vivo. (A) Representative SMAD3 and LOX immunohistochemistry in control and PRF-treated Achilles tendon repair tissue on postoperative day 14. (B) Quantification of SMAD3-positive and LOX-positive cells over time. (C, D) Representative double immunofluorescence images (C) and relative SMAD3-positive/LOX-positive double-positive cell counts (D) on day 14. Counts were normalized to the control mean, set to 1. SMAD3, magenta; LOX, green; Hoechst, blue. (E) Schematic illustration of the biochemical analysis of injured Achilles tendon tissues collected on postoperative day 28. (F–H) Hydroxyproline content (F), LOX enzymatic activity (G), and PYD levels (H) in injured Achilles tendon tissues. All three measurements were normalized to tissue wet weight and expressed relative to the control mean, set to 1. (I) Representative polarized-light images of Sirius red-stained injured Achilles tendon sections on postoperative days 14, 28, and 42. (J) Collagen fiber angular dispersion, with lower values indicating greater alignment. (K, L) Yellow–orange and green birefringent areas, respectively, expressed as percentages of the repair-region ROI. These color classes correspond to the operational designations “mature” (yellow–orange) and “immature” (green) collagen used in the figure. (M) Mature area index, calculated as 100 × A_Y/(A_Y + A_G), where A_Y and A_G are the yellow–orange and green birefringent areas, respectively. Data are presented as mean ± SD. n = 5 independent animals per group per time point. Representative images in (A), (C), and (I) were selected from the corresponding animal groups. For cell counting in (B) and (D), measurements from three fields were averaged to obtain one value per animal. Each biochemical assay in (F–H) was performed once per animal sample. For (J–M), one whole-region measurement was obtained per animal. Statistical analyses used unpaired, two-tailed Student’s t-tests for (D) and (F–H), and ordinary two-way ANOVA followed by Šídák’s multiple-comparisons test for (B) and (J–M). Scale bars: 200 µm (A, C) and 1 mm (I).

We further investigated whether PRF increases LOX enzymatic activity and collagen cross-link maturation *in vivo* (**Figure 7E**). Consistent with our earlier histological and biochemical findings, hydroxyproline content did not differ significantly between PRF-treated and control tendons, indicating no detectable increase in total collagen content following PRF treatment (**Figure 7F**). In contrast, PRF-treated tendons exhibited significantly higher LOX enzymatic activity and increased PYD collagen cross-link levels (**Figure 7G and 7H**). These findings recapitulate the biochemical changes observed in PRF-treated tenocyte cultures and demonstrate that PRF enhances collagen cross-link maturation within the healing tendon without a concomitant increase in overall collagen content. The dissociation between collagen abundance and cross-link maturation further supports the notion that PRF preferentially enhances the structural quality of the collagen matrix rather than simply promoting collagen accumulation.

As described above, PRF is a gel-like material composed of a fibrin matrix. To determine whether the beneficial effects of PRF could be attributed solely to its function as a fibrin scaffold, we included an FC group as a fibrin scaffold control for comparison. Although FC provides a fibrin-based matrix, it lacks the same preparation-dependent enrichment of platelets and associated growth factors characteristic of PRF (15, 24). Collagen matrix organization and maturation were assessed using polarized-light microscopy of Sirius red-stained sections (**Supplementary Figure 7A–E**). Interestingly, FC treatment did not significantly enhance collagen maturation compared with controls, whereas PRF treatment significantly enhanced collagen maturation compared with both control and FC treatments. These findings suggest that the beneficial effects of PRF on collagen maturation extend beyond its function as a fibrin scaffold alone.

Collectively, the convergence of histological, biochemical, and structural evidence demonstrates that PRF enhances LOX enzymatic activity, promotes mature collagen cross-link formation, and improves collagen fiber organization during Achilles tendon healing *in vivo* (**Figure 7I–M**), providing a potential mechanism underlying its beneficial effects on tendon mechanical properties.

## Discussion

In this study, we established a rat Achilles tendon injury model that reproducibly recapitulates persistent pathological tendon elongation and demonstrated that PRF attenuated tendon elongation and improved both the mechanical properties of the injured tendon and locomotor function. Importantly, PRF did not significantly increase total collagen content but instead enhanced LOX activity, promoted the formation of mature collagen cross-links, and improved collagen fiber alignment. Mechanistically, our findings identify two complementary cellular responses to PRF; AKT-dependent tenocyte proliferation, partially mediated by FGFR signaling, and TGF-βR–SMAD3-associated LOX upregulation and collagen cross-link maturation. These findings provide a mechanistic framework for understanding how PRF promotes functional tendon repair and highlight collagen matrix quality, rather than collagen abundance alone, as a potentially critical determinant of successful Achilles tendon healing.

A key feature of our rat model is the creation of a small gap between the Achilles tendon ends that is maintained after suturing, allowing reproducible induction of pathological tendon elongation. This approach also facilitates identification of the injury site, enabling detailed longitudinal histological assessment of the healing process. In this model, Achilles tendon length in the control group remained close to normal on postoperative day 1 but increased to approximately 1.3 times the normal length by day 4 and reached approximately 1.5 times the normal length on days 14 and 28. This elongation persisted through day 42, suggesting that pathological tendon elongation begins during the early stages of repair. Several clinical studies have similarly documented the early development of Achilles tendon elongation following rupture. An MRI-based study demonstrated substantial elongation of the soleus-associated portion of the Achilles tendon as early as one week after surgical repair (25), whereas another clinical study reported considerable tendon elongation between postoperative weeks 2 and 6 (26). These observations are consistent with our finding that pathological tendon elongation develops early during the healing process. Importantly, although tendon elongation was also observed initially in the PRF-treated group, it gradually decreased, with tendon length approaching normal values by day 42. PRF treatment also improved the mechanical properties of the injured tendon and locomotor function. Our model therefore provides a useful experimental platform for investigating the development of pathological tendon elongation and comprehensively evaluating the effects of therapeutic interventions on tissue repair, mechanical properties, and functional recovery.

One of the most important findings of this study is that PRF-mediated improvements in tendon mechanical properties and locomotor function were associated with improved collagen quality rather than an increase in total collagen content. Previous studies of tendon repair have frequently used collagen synthesis and accumulation as indicators of tissue regeneration (7, 9, 27). Despite substantial improvements in mechanical properties and locomotor function in the PRF-treated group, we observed no significant increase in type I or type III collagen protein levels or hydroxyproline content. Instead, transcriptomic profiling of PRF-treated primary tenocytes identified *Lox* as a prominent candidate associated with extracellular matrix remodeling. LOX catalyzes the oxidative deamination of lysine and hydroxylysine residues, initiating the formation of covalent collagen cross-links that contribute to matrix stability and mechanical integrity (19, 20). Consistent with this finding, injured tendons from PRF-treated animals exhibited increased LOX expression and enzymatic activity, together with elevated levels of PYD, a mature collagen cross-link. Collagen fiber alignment was also improved. Although the contribution of collagen maturation to pathological tendon elongation and functional recovery following Achilles tendon injury remains poorly understood, our study demonstrated that PRF-mediated attenuation of pathological tendon elongation and improvement in functional outcomes were accompanied by increased LOX activity and mature collagen cross-link formation. These findings suggest that collagen maturation, rather than collagen abundance, may be an important determinant of the mechanical properties of repaired tendons. Furthermore, our results support the possibility that promoting collagen maturation could represent a therapeutic strategy for improving functional Achilles tendon repair.

The present study further identifies TGF-βR–SMAD3 signaling as a molecular pathway linking PRF stimulation to collagen matrix maturation. In primary tenocytes, PRF induced SMAD3 phosphorylation and nuclear translocation, whereas pharmacological inhibition of either TGF-βR or SMAD3 significantly attenuated PRF-induced LOX protein expression, enzymatic activity, and PYD accumulation. These findings are consistent with previous observations in rat cardiac fibroblasts, in which pharmacological inhibition of SMAD3 suppressed TGF-β1-induced LOX expression (28). Our study extends these observations to tendon biology by linking TGF-βR–SMAD3 signaling not only to LOX expression but also to enzymatic activity and mature collagen cross-link formation (29). Furthermore, analysis of an independent single-cell transcriptomic dataset identified a *Lox*-high tenocyte state during Achilles tendon healing, characterized by elevated inferred TGF-β pathway and SMAD3 regulon activities and enrichment of collagen maturation-associated transcriptional programs (21). Importantly, the association between *Lox* expression and collagen fibril organization persisted after excluding structural collagen genes, suggesting that this transcriptional state encompasses biological processes beyond collagen synthesis alone. The identification of genes involved in collagen folding, post-translational modification, procollagen processing, and cross-link formation further supports the existence of a coordinated matrix maturation program during endogenous tendon healing. Although the single-cell dataset did not include PRF-treated animals, these observations provide independent biological support for the relevance of the TGF-β/SMAD3–LOX-associated pathway in tendon repair. Together with the increased abundance of SMAD3⁺/LOX⁺ cells and enhanced LOX activity observed in PRF-treated tendons, these findings support a model in which PRF engages an endogenous matrix maturation program to facilitate structural tendon recovery.

Another important implication of our findings concerns the temporal coordination of cellular proliferation and extracellular matrix maturation during tendon healing. By systematically examining the healing process on postoperative days 1, 4, 7, 14, 28, and 42, we identified two temporally distinguishable responses to PRF treatment. During the early phase of repair, PRF enhanced cellular proliferation, with increased numbers of AKT⁺/Ki-67⁺ cells on day 4 and peak cellularity on day 7. Mechanistic experiments in primary tenocytes demonstrated that this proliferative response was dependent on AKT signaling, with FGFR signaling contributing to its upstream activation. During the subsequent phase of healing, increased SMAD3 and LOX co-expression became prominent on day 14, followed by enhanced LOX enzymatic activity and mature collagen cross-link accumulation on day 28. This temporal pattern is consistent with a sequential process of tendon healing in which cellular proliferation and tissue formation are followed by extracellular matrix maturation and the acquisition of mechanical strength (7, 8). In rat cardiac fibroblasts, treatment with the SMAD3 inhibitor (SIS3) has been shown to suppress TGF-β1-induced LOX expression (28). These findings have important implications for the development of therapeutic strategies for Achilles tendon rupture. Because collagen maturation occurs during the later stages of repair rather than being confined to the initial phase, effective treatments may need to maintain biological activity at least until this stage. Accordingly, transient biological stimulation, such as that provided by PRP (15), may be insufficient to achieve adequate functional recovery following Achilles tendon rupture. Consistent with this hypothesis, PRF, which exhibits prolonged biological activity, promoted not only early cellular proliferation but also subsequent collagen maturation, including increased LOX expression, and improved tendon function. These findings highlight the importance of considering the temporal progression of tendon healing when developing therapeutic strategies for Achilles tendon rupture. However, it remains unclear whether both early cellular proliferation and subsequent collagen maturation are required for functional recovery or whether promoting collagen maturation alone would be sufficient. Determining the relative contributions of these processes will be an important direction for future research.

Several limitations of this study warrant consideration. First, we did not establish whether insufficient collagen maturation directly causes pathological tendon elongation. In addition, we did not provide direct evidence that PRF-induced increases in LOX expression and activity are required for the attenuation of tendon elongation or the improvement of mechanical properties. Further studies using pharmacological inhibition or genetic manipulation of LOX will be necessary to establish these causal relationships. Second, PRF contains a complex mixture of growth factors and blood-derived components (18, 30), and we did not identify the specific factors responsible for promoting cellular proliferation or collagen maturation. Furthermore, the relative contributions of the physical properties of the fibrin matrix and the biological activity of PRF were not independently determined. Third, our study employed a single rat injury model in which a 4-mm tendon gap was maintained after suturing. Although this model enabled reproducible assessment of pathological tendon elongation, it differs from conventional end-to-end repair of acute Achilles tendon rupture. Validation in alternative injury and repair models, including those incorporating clinically relevant rehabilitation protocols, will be important to establish the generalizability of our findings. Fourth, only male rats were included, and potential differences associated with sex or age were not evaluated. Further studies are needed to determine whether the therapeutic effects of PRF are preserved across different biological backgrounds. Fifth, the healing tendon contains heterogeneous cell populations, including resident tenocytes, tendon progenitor cells, vascular cells, and infiltrating immune cells (21). Although our in vitro experiments established direct responses of primary tenocytes to PRF and the single-cell transcriptomic analysis identified tenocytes as a prominent *Lox*-expressing population, the increased numbers of AKT-, SMAD3-, and LOX-positive cells observed in vivo cannot be attributed exclusively to tenocytes. Furthermore, immunostaining for total AKT and SMAD3 does not directly establish pathway activation in vivo. Cell type-specific analyses, lineage-tracing approaches, and assessment of phosphorylated signaling intermediates will be necessary to define the cellular sources and functional contributions of these responses. Finally, tendon length was assessed using histological sections, whereas mechanical properties were evaluated by ex vivo tensile testing. These measurements provide complementary but distinct information regarding tendon geometry and mechanical behavior and do not directly capture tendon deformation under physiological loading. Longitudinal imaging combined with in vivo biomechanical assessment would help clarify the relationship between collagen matrix maturation, tendon elongation, and functional recovery. Addressing these limitations will help clarify how PRF regulates cellular responses and collagen maturation during tendon healing and establish the mechanisms underlying its effects on pathological tendon elongation and functional recovery.

In conclusion, our study demonstrates that PRF attenuates persistent pathological Achilles tendon elongation and improves mechanical integrity and locomotor function without a detectable increase in total collagen content. Mechanistically, PRF engages complementary signaling pathways associated with early AKT-dependent tenocyte proliferation and subsequent TGF-βR–SMAD3-associated LOX upregulation and collagen cross-link maturation. These findings suggest that successful functional tendon repair depends not simply on the generation of new collagen but also on the acquisition of an appropriately organized and mechanically competent extracellular matrix. By identifying collagen matrix maturation as a potential therapeutic target, our study provides a mechanistic rationale for the development of biologic interventions aimed at restoring physiological tendon architecture and function following Achilles tendon rupture.

## Materials and Methods

### Animals and Achilles tendon injury model with PRF treatment

All animal procedures were approved by the Institutional Animal Care and Use Committee of Mie University (approval no. 30-9) and performed in accordance with institutional guidelines. Male Sprague–Dawley rats were purchased from Japan SLC (Shizuoka, Japan) at 8–10 weeks of age and used at 13–15 weeks of age for surgery or tenocyte isolation for primary culture. Sex-dependent responses were not evaluated. General anesthesia was induced by intramuscular injection of ketamine hydrochloride (50 mg/kg; Ketalar, Daiichi Sankyo, Tokyo, Japan) and xylazine (2.5 mg/kg; Selactar, Elanco Japan, Tokyo, Japan). Adequate anesthesia was confirmed by the absence of a withdrawal reflex. The right hindlimb was shaved and disinfected with 90% ethanol, and a longitudinal skin incision was made to expose the Achilles tendon. A 4-mm full-thickness gap was created beginning 4 mm proximal to the calcaneal insertion, while the plantaris tendon was preserved as an internal splint (31, 32). The Achilles tendon was repaired while maintaining the 4-mm gap without approximating the cut ends (32). Rats were randomly assigned to control and platelet-rich fibrin (PRF)-treated groups.

In the PRF group, one PRF clot prepared from 1.5 mL of whole blood was trimmed to fit the gap and secured by passing the repair suture through the material. Tendons were repaired using a modified Kessler core stitch with 5-0 nylon (Ethilon; Johnson & Johnson, New Brunswick, NJ, USA) (31). Control tendons underwent the same repair without implantation of PRF or another material. The skin was closed with 5-0 nylon, and animals were allowed unrestricted cage activity without postoperative immobilization.

Animals were euthanized on postoperative days 1, 4, 7, 14, 28, and 42 for tissue collection. Histological specimens included the Achilles tendon, its calcaneal insertion, and the proximal gastrocnemius–soleus muscle. Separate specimens were used for biomechanical testing. Tendon tissues collected on days 14 and 28 were snap-frozen in liquid nitrogen for immunoblotting, and repair-site tissues collected on day 28 were used for biochemical assays. Locomotor assessments were performed before tissue collection.

### Preparation of blood-derived and MSC-conditioned media

Conditioned media from blood-derived preparations and mesenchymal stem cells (MSCs) were compared for their effects on tenocytes. Blood-derived preparations comprised PRF, fibrin clot (FC), platelet-rich plasma (PRP), platelet-poor plasma (PPP), peripheral blood serum (PeriB), and cardiac blood serum (CardB). MSC-conditioned media were obtained from rat synovial, adipose, and bone marrow MSCs. Each preparation was incubated in a total volume of 1.25 mL of Dulbecco’s modified Eagle’s medium (DMEM) containing 0.5% fetal bovine serum (FBS). This common medium volume standardized the screening conditions but did not establish equivalent platelet, growth-factor, or cellular doses. Blood for PRF, FC, PRP, PPP, and CardB preparation was collected by cardiac puncture from 12–13-week-old rats. Peripheral blood was collected from the tail vein.

PRF and FC were prepared from 1.5 mL of whole blood collected into tubes without anticoagulant. For PRF preparation, blood was centrifuged at 800 × g for 10 min at room temperature. The PRF layer was separated from the red blood cell fraction and compressed with sterile gauze (33). FC was prepared by gently stirring freshly collected blood with a sterile glass rod for 10 min (34). Each complete clot was incubated in 1.25 mL of DMEM containing 0.5% FBS at 37°C in 5% CO₂. Conditioned media were collected on days 1, 4, and 7, and the withdrawn medium was replaced with an equal volume of fresh medium.

PRP and PPP were prepared from 1.5 mL of whole blood using a double-spin centrifugation protocol (35). Each preparation was mixed with DMEM containing 0.5% FBS to a total volume of 1.25 mL and incubated at 37°C. For serum preparation, peripheral and cardiac blood samples were collected without anticoagulant, allowed to clot for 30–60 min at room temperature, and centrifuged at 1,500 × g for 10 min. Each serum preparation was mixed with DMEM containing 0.5% FBS to a total volume of 1.25 mL. Conditioned media from PRP, PPP, PeriB, and CardB preparations were collected on days 1, 4, and 7.

Rat synovial, adipose, and bone marrow MSCs were expanded in culture (36). Conditioned media were prepared by collecting and clarifying culture supernatants, using a procedure similar to that reported for rat bone marrow MSC-conditioned medium (37). For the present study, MSCs were cultured to 70–80% confluence, washed with phosphate-buffered saline (PBS), and incubated in 1.25 mL of DMEM containing 0.5% FBS at approximately 1 × 10⁵ cells/mL. Conditioned media were collected on days 1, 4, and 7, followed by medium replenishment. All collected media were clarified by centrifugation, passed through a 0.22-µm filter, aliquoted, and stored at −80°C until use.

### Preparation and use of PRF-conditioned medium

To examine the persistence of PRF bioactivity in vitro, PRF-conditioned media collected on days 1, 4, 7, and 14 were applied to tenocytes at 10% (v/v). Relative viable cell number was estimated using the MTS assay described below. These collection times were distinct from the 24-h exposure period used to assess the response of tenocytes to each conditioned medium. Tenocytes cultured without PRF-conditioned medium served as the control (Con), and blank-corrected MTS values were normalized to the control mean, set to 1. Different independent PRF preparations were used for each collection time. For subsequent mechanistic experiments, PRF prepared from 1.5 mL of whole blood was incubated in 1.25 mL of DMEM containing 0.5% FBS for 7 days at 37°C. The collected medium was clarified by centrifugation and filtration. Unless otherwise specified, this day-7 PRF-conditioned medium was used at a final concentration of 60 µL/mL in all subsequent in vitro experiments.

### Isolation and culture of tenocytes

Primary tendon-derived cells were isolated from the Achilles tendons of 13–15-week-old Sprague–Dawley rats by enzymatic digestion, using an approach similar to that reported for rat Achilles tenocytes (38). The paratenon and surrounding soft tissues were removed under a stereomicroscope. Tendons were excised, minced, washed with PBS, and digested in 0.2% collagenase type I (Roche, 11213873001) for 2 h at 37°C with gentle agitation. The suspension was passed through a 70-µm cell strainer (Falcon, 353350) and centrifuged. Cells were cultured in DMEM (Gibco, 11965118) supplemented with 10% FBS (Biosera, 554-02155), 1% penicillin–streptomycin (Gibco, 15140-148), 1% kanamycin (Nacalai Tesque, 11981-04), and 0.1% amphotericin B (Sigma-Aldrich, A2942). Nonadherent cells were removed by changing the medium after 24 h. Cultures were maintained at 37°C in 5% CO₂, and cells at passages 2–5 were used.

The tendon-associated phenotype was assessed by immunofluorescence staining using a rabbit polyclonal anti-tenomodulin antibody (Bioss, bs-7525R; 1:100). Images were acquired using a BX53 microscope equipped with a DP74 digital camera (Olympus, Tokyo, Japan). All evaluated cells were positive for tenomodulin (TNMD; 100%). These tendon-derived cells are referred to as tenocytes throughout the study.

### In vitro screening of conditioned media

Tenocytes were seeded at 1.0 × 10³ cells/well in 96-well plates containing DMEM with 10% FBS and allowed to adhere overnight. The medium was replaced with DMEM containing 0.5% FBS supplemented with the indicated conditioned medium at a final concentration of 10% (v/v). After 24 h, relative viable cell number was estimated using the MTS assay. The day-1, day-4, and day-7 labels indicate conditioned-medium collection times rather than the duration of tenocyte exposure. For Figure 1F, blank-corrected absorbance values from eight independent samples per condition at each collection time were averaged to obtain 30 condition-by-time means. These means were standardized as z = (x − μ)/σ, where μ and σ are the mean and population standard deviation of the 30 means. Statistical comparisons at the day-7 endpoint used replicate-level blank-corrected MTS measurements rather than the displayed z-scores.

### Evaluation of viable cells assay by MTS assay

Relative viable cell number was estimated using the CellTiter 96 AQueous One Solution Cell Proliferation Assay (MTS; Promega, G3580). Tenocytes were seeded at 1.0 × 10³ cells/well in 96-well plates and exposed to the indicated treatments for 24 h. MTS reagent was added according to the manufacturer’s instructions. After incubation for 2 h at 37°C, absorbance was measured at 490 nm using a microplate reader. For relative MTS plots, blank-corrected absorbance values were normalized to the indicated reference mean and used as an indirect estimate of relative viable cell number rather than an absolute cell count. The screening heatmap in Figure 1F was standardized separately as described above.

### Cell counting and proliferation assays

Cell number was measured directly by counting Hoechst-stained nuclei after PRF-conditioned-medium treatment. Images were acquired using a BZ-X710 all-in-one fluorescence microscope (Keyence, Osaka, Japan) and analyzed using the Analyze Particles function in ImageJ with a fixed threshold and size filter (39). Counts from three fields per well were averaged to obtain one value per well and expressed relative to the control. Proliferation was assessed separately by Ki-67 immunofluorescence, as described below.

### Treadmill running test

Locomotor performance was assessed using a treadmill running test. Rats underwent an acclimation run beginning at 5 m/min, with the speed gradually increased to 20 m/min. Animals then ran at 20 m/min for 3 min. A rear shock grid delivering 0.2 mA encouraged forward running. Effective running time was defined as the time spent running without contacting the shock grid, divided by the 180-s test duration and multiplied by 100. Assessments were performed on postoperative days 1, 4, 7, 14, and 28.

### BBB open-field locomotor assessment

Hindlimb locomotion was assessed using the Basso, Beattie, and Bresnahan (BBB) open-field scale (40). Rats were observed individually in an open field for 4 min on postoperative days 1, 4, 7, 14, 28, and 42. Two independent observers blinded to treatment scored locomotion on the 0–21 scale, and their scores were averaged. For presentation as a percentage of the maximum score, the mean score was divided by 21 and multiplied by 100.

### Biomechanical testing

Tensile properties were assessed on postoperative days 14 and 28. The gastrocnemius–soleus muscle, Achilles tendon, and calcaneus were dissected while preserving their anatomical continuity. Specimens were mounted in a custom-built uniaxial tensile testing device developed in collaboration with the Department of Engineering, Mie University. The proximal muscle and distal calcaneus were secured using spiked metal clamps to limit slippage. Before testing, tendon length, width, and thickness were measured three times using a microcaliper, and the mean measurements were used for subsequent calculations. Tendons were loaded at a constant displacement rate of 310 µm/s until failure, with load–displacement data recorded continuously. Each specimen underwent one test to failure. Failure load was defined as the maximum recorded load. Structural stiffness was calculated from the slope of the linear region of the load–displacement curve. Cross-sectional area was estimated as (π/4) × width × thickness. Engineering stress was calculated as load divided by the initial cross-sectional area, and failure stress was the maximum engineering stress. Engineering strain was calculated as actuator displacement divided by the initial gauge length, measured from the musculotendinous junction to the calcaneal insertion. Strain at failure was expressed as a percentage. Young’s modulus was calculated from the slope of the linear region of the stress–strain curve. Cross-sectional area was also analyzed as a morphological outcome. Strain at failure was evaluated separately from postoperative tendon length measured on histological sections.

### Histology and H&E-based assessment

At each collection time, hindlimb specimens containing the Achilles tendon, its calcaneal insertion and proximal gastrocnemius–soleus muscle were collected. Specimens were fixed in 4% paraformaldehyde for 1 week at 20°C with the ankle held at 90°, decalcified in 0.5 mol/L EDTA (pH 7.5) for 1 week, dehydrated, cleared, and embedded in paraffin. Sagittal sections, 10 µm thick, were obtained through the center of the repair site. After deparaffinization and rehydration, sections were stained with hematoxylin and eosin (H&E). H&E sections were used to examine repair-tissue morphology, hemorrhage, cellular accumulation, matrix formation, and residual PRF. They were also used to quantify cell number and PRF persistence and to assess tendon length, as described in the following subsection. For cell counting, three nonoverlapping fields were acquired within the central repair region using a BX53 microscope equipped with a DP74 digital camera or a BZ-X710 microscope. Images were converted to 8-bit, nuclei were segmented by thresholding, and particles within a predefined size range were counted using ImageJ. The three field counts were averaged to obtain one value per animal. PRF persistence was assessed on postoperative days 1, 4, 7, and 14 using low-magnification H&E overview images acquired with the BZ-X710. Residual PRF was identified morphologically and manually outlined in ImageJ. Residual PRF area was normalized to the square of calcaneal length and expressed relative to the mean normalized value on day 1, set to 100%. One whole-region measurement was obtained per specimen.

### Histological assessment of tendon length

Tendon length was measured on low-magnification H&E images showing the gastrocnemius musculotendinous junction and calcaneal insertion. Images were acquired at the same magnification using the BZ-X710. The distance from the musculotendinous junction to the Achilles tendon insertion on the calcaneus was measured along the tendon axis in ImageJ. Each measurement was normalized to the mean length of intact Achilles tendons. One measurement was obtained per animal.

### Immunohistochemistry

Immunohistochemistry was used to assess proliferating cells, macrophage-associated cellular responses, vascularization, and the distribution of AKT, SMAD3, LOX, and hydroxyproline-positive matrix. Deparaffinized and rehydrated sections underwent antigen retrieval in citrate buffer (pH 6.0) using a water bath. Endogenous peroxidase was blocked with 0.3% hydrogen peroxide in methanol for 10 min, followed by blocking with 5% normal goat serum in PBS for 30 min at room temperature. Sections were incubated overnight at 4°C with antibodies against Ki-67 (clone SolA15; Thermo Fisher Scientific/eBioscience; 1:400), CD68 (Abcam, ab125212; 1:1000), CD206/MRC1 (Abcam, ab64693; 1:5000), CD31 (Abcam, ab182981; 1:200), AKT (GeneTex, GTX28805; 1:200), LOX (Abcam, ab310965; 1:200), SMAD3 (Cell Signaling Technology, #9523; 1:1000), or hydroxyproline (Cell Signaling Technology, #73812; 1:50). After washing, sections were incubated with an appropriate biotinylated secondary antibody, followed by streptavidin–HRP for 30–60 min using a labeled streptavidin–biotin system. Immunoreactivity was visualized with 3,3′-diaminobenzidine, and nuclei were counterstained with hematoxylin. Images were acquired using a BX53 microscope equipped with a DP74 digital camera (Olympus). Ki-67-positive nuclei were counted to assess proliferation. CD68-positive and CD206/MRC1-positive cells were quantified to characterize macrophage-associated responses, and CD31-positive vessels were counted to assess vascularization. AKT-, SMAD3-, and LOX-positive cells were quantified to assess the cellular distribution of these proteins. Three fields within the repair region were evaluated at 200× magnification by a blinded observer, and counts were averaged to obtain one value per animal. For hydroxyproline staining, heat-induced antigen retrieval was performed for 5 min. The positive area within the central repair region was measured by color thresholding in ImageJ and expressed as a percentage of the region of interest (ROI). For the relative presentation in Figure 4C, hydroxyproline-positive area fractions were further normalized to the corresponding control mean at each time point, set to 1. One whole-region measurement was obtained per specimen.

### Immunofluorescence in tendon tissue

Tissue immunofluorescence was used to assess AKT/Ki-67 and SMAD3/LOX co-labeling. Sections were deparaffinized, rehydrated, and subjected to antigen retrieval and blocking as described above. Primary antibodies were directed against AKT (GeneTex, GTX28805; 1:200), Ki-67 (clone SolA15; 1:400), LOX (Abcam, ab310965; 1:200), and SMAD3 (Cell Signaling Technology, #9523; 1:1000). Appropriate Alexa Fluor 488- or 555-conjugated secondary antibodies were applied, and nuclei were counterstained with Hoechst 33342. Images were acquired at 200× magnification using the BZ-X710 all-in-one fluorescence microscope. AKT/Ki-67 double staining was performed on day-4 sections, and SMAD3/LOX double staining on day-14 sections. Marker-positive and double-positive cells were counted in three fields within the repair region by a blinded observer. Counts were averaged to obtain one value per animal. For the relative presentation of double-positive cell counts in Figures 3L and 7D, values were normalized to the corresponding control mean, set to 1.

### Immunofluorescence in cultured tenocytes

Ki-67 immunofluorescence was used to assess proliferation, whereas AKT and SMAD3 staining was used to assess nuclear localization. Cells were fixed in 4% paraformaldehyde, permeabilized with 0.1% Triton X-100, and blocked with 5% normal goat serum for 30 min. Cells were incubated overnight at 4°C with antibodies against Ki-67 (clone SolA15; 1:400), AKT (GeneTex, GTX28805; 1:200), or SMAD3 (Cell Signaling Technology, #9523; 1:1000), followed by appropriate Alexa Fluor-conjugated secondary antibodies (Invitrogen, A21202, A21206, A10036, and A10040). Nuclei were counterstained with Hoechst 33342 (Sigma-Aldrich, B2261). Ki-67-positive and total Hoechst-positive nuclei were counted in three randomly selected fields per well. The Ki-67-positive fraction was calculated as the number of Ki-67-positive nuclei divided by the total number of nuclei × 100. Nuclear AKT or SMAD3 localization was identified by fluorescence overlapping Hoechst-positive nuclei. The percentage of cells with nuclear signal was calculated relative to the total number of Hoechst-positive cells. Field measurements were averaged to obtain one value per well. Except for TNMD staining, images of cultured cells were acquired using the BZ-X710 under identical exposure settings across treatment groups. Quantification was performed by a blinded observer.

### Alcian blue staining

Alcian blue staining was used to assess glycosaminoglycan-rich matrix within the repair region. Deparaffinized and rehydrated sections were stained with 1% Alcian blue 8GX (Sigma-Aldrich, A3157; pH 2.5) for 30 min, rinsed in running tap water, counterstained with nuclear fast red, dehydrated, cleared, and mounted. Low-magnification images of the repair region were acquired for quantification using a BX53 microscope equipped with a DP74 digital camera (Olympus). Alcian blue-positive areas were quantified using ImageJ within a manually defined polygonal region of interest (ROI) encompassing the entire Achilles tendon injury site. RGB images were converted to HSB stacks, and the hue channel was thresholded at values of 128–156 on an 8-bit scale. The images were converted to binary masks and analyzed using Analyze Particles with a minimum particle size setting of 10 and “Exclude on edges” disabled. The positive area was expressed as a percentage of the ROI area. One whole-region measurement was obtained per specimen.

### Assessment of collagen fiber organization by Sirius red staining

Sirius red staining was used to assess collagen fiber organization and birefringence patterns. Sections were stained with 0.5% Sirius red (Direct Red 80; Sigma-Aldrich, 365548) in saturated picric acid for 60 min, rinsed briefly in 0.5% acetic acid, dehydrated, cleared, and mounted. Sections were examined under polarized light using a BX53 microscope equipped with a DP74 digital camera (Olympus), and low-magnification images of the central repair region were acquired under identical exposure conditions on postoperative days 14, 28, and 42. RGB images were converted to hue, saturation, and brightness (HSB) stacks in ImageJ. On the 8-bit hue channel, nonoverlapping thresholds of 20–49 and 50–130 were used to define the yellow–orange and green birefringent areas, respectively. Separate binary masks were generated, and the same ROI was applied to both masks for area measurements. The area of each color class was divided by the ROI area and multiplied by 100. Pixels outside these hue ranges were excluded from both categories, and identical thresholds were applied across all groups and time points. The mature area index (%) was calculated as 100 × A_Y/(A_Y + A_G), where A_Y and A_G represent the measured yellow–orange and green birefringent areas, respectively. The terms “mature” and “immature” were used as operational color classifications rather than direct measures of collagen maturation or biochemical cross-link density (41, 42). Fiber alignment was assessed separately using the local gradient orientation method in the ImageJ Directionality plugin (https://imagej.net/plugins/directionality) (39). Images were converted to 8-bit grayscale and processed with a Gaussian blur (σ = 2.0 pixels). Orientation histograms were generated using 90 bins over −90° to 90°. Angular dispersion was used as an index of fiber alignment, with lower values indicating greater alignment. Gaussian smoothing was applied only to the fiber orientation analysis, not to hue-based area quantification. One whole-region measurement was obtained per specimen.

### Pharmacological inhibitor experiments

To examine FGFR/AKT involvement in PRF-induced cellular responses, tenocytes were pretreated for 1 h with the pan-FGFR inhibitor FIIN-2 (at 100 nM) or the AKT inhibitor MK-2206 (at 5 µM), followed by the addition of PRF-conditioned medium in the presence of the respective inhibitor (43, 44). Relative viable cell number was estimated using MTS, proliferation was assessed by Ki-67 staining, and AKT phosphorylation was examined by immunoblotting. To examine TGF-β receptor/SMAD3 involvement in LOX expression and collagen-related responses, tenocytes were pretreated for 1 h with the TGF-β receptor inhibitor (LY2109761) at 10 µM or the SMAD3 inhibitor (SIS3) at 5 µM, followed by the addition of PRF-conditioned medium in the presence of the respective inhibitor (45, 46). SMAD3 phosphorylation and LOX expression were examined by immunoblotting, and LOX activity, hydroxyproline, PYD, and soluble collagen were measured using the assays described below. Inhibitors were prepared as DMSO stocks and diluted in DMEM containing 0.5% FBS. Corresponding vehicle controls received the same final DMSO concentration.

### Immunoblotting

For in vitro immunoblotting analyses, tenocytes were lysed in RIPA buffer containing 50 mM Tris-HCl (pH 7.4), 150 mM NaCl, 1% NP-40, 0.5% sodium deoxycholate, 0.1% SDS, and 1 mM EDTA, supplemented with protease and phosphatase inhibitors (Roche, 1186153001). For in vivo immunoblotting, snap-frozen Achilles tendon tissues were homogenized in the same buffer supplemented with protease and phosphatase inhibitors. Equal amounts of protein were separated by SDS–PAGE and transferred onto PVDF membranes. Membranes used for phosphoprotein detection were blocked in 2% BSA in Tris-buffered saline containing 0.1% Tween-20 (TBS-T), whereas membranes used for total protein detection were blocked in 5% skim milk in TBS-T. Membranes were incubated with primary antibodies against p-AKT (Cell Signaling Technology, #9271; 1:1000), total AKT (GeneTex, GTX28805; 1:1000), p-SMAD3 (Cell Signaling Technology, #9520; 1:1000), total SMAD3 (Cell Signaling Technology, #9523; 1:1000), LOX (Abcam, ab310965; 1:200), COL1A1 (Abcam, ab270993; 1:1000), COL3A1 (Novus Biologicals, NB600-594; 1:1000), or β-actin (Sigma-Aldrich, #A5316; 1:5000). After incubation with HRP-conjugated secondary antibodies (DAKO, P0447 and P0448), bands were visualized using enhanced chemiluminescence reagents (Thermo Scientific, #32132) and imaged. For in vivo collagen immunoblots, background-corrected COL1A1 and COL3A1 band intensities were normalized to β-actin and expressed relative to the corresponding control mean at each postoperative time point, set to 1. For short-term signaling assays, tenocytes were cultured in DMEM containing 0.5% FBS and stimulated with PRF-conditioned medium. Cells were harvested at 0, 1, 5, 15, 30, and 60 min after stimulation to evaluate p-AKT, total AKT, p-SMAD3, and total SMAD3. For collagen-expression analysis, tenocytes were treated with PRF-conditioned medium for 72 h. Cell lysates were prepared as described above, and background-corrected COL1A1 and COL3A1 band intensities were normalized to β-actin. For display in Supplementary Figure 4B, the normalized values for each protein were divided by the corresponding control mean, set to 1. For LOX expression analysis in vitro, both cell-associated and secreted fractions were evaluated. Cell-layer lysates were prepared as described above. Culture supernatants were collected, centrifuged to remove debris, and analyzed by immunoblotting using equal sample volumes. The detected LOX band corresponded predominantly to the mature form. For the LOX time-course analyses in Figures 4H and 4I, samples were collected at 0, 12, 24, and 48 h after PRF-conditioned-medium treatment.

### LOX activity assay

Tenocytes were treated with PRF-conditioned medium for 72 h. Culture supernatants were collected and centrifuged to remove debris, and cell-layer fractions were collected after PBS washing. LOX activity in both fractions was measured using the Amplite Fluorimetric Lysyl Oxidase Assay Kit, Red (AAT Bioquest, 15255), according to the manufacturer’s instructions. Measurements were normalized to the corresponding cell number determined by direct counting with a hemocytometer. Cell-number-normalized values were expressed relative to the corresponding control mean, set to 1. For in vivo measurements, repair-site tendon tissues collected on postoperative day 28 were snap-frozen and homogenized in assay buffer. LOX activity was measured using the same assay and normalized to tissue wet weight. Relative values were expressed against the corresponding control mean, set to 1. Day 28 was selected to examine matrix remodeling during tendon healing (8).

### Hydroxyproline assay

Hydroxyproline content was measured as a collagen-content-related endpoint using the Hydroxyproline Assay Kit (Abcam, ab222941). For in vitro measurements, cell-layer fractions were collected after 72 h of PRF-conditioned-medium treatment and PBS washing. Results were normalized to the corresponding cell number determined using a hemocytometer. Cell-number-normalized values were expressed relative to the corresponding control mean, set to 1. For in vivo measurements, repair-site tendon tissues collected on postoperative day 28 underwent acid hydrolysis using 12 N HCl at 95°C for 24 h, followed by alkaline hydrolysis using 10 N NaOH at 110°C for 2 h before the hydroxyproline assay. Measurements were normalized to tissue wet weight and expressed relative to the control mean where indicated.

### Pyridinoline assay

Pyridinoline (PYD) content was measured as an endpoint of mature collagen cross-links using the MicroVue PYD EIA kit (QuidelOrtho, 8010), with samples processed according to the manufacturer’s protocol. For in vitro measurements, cell-layer fractions were collected after 72 h of PRF-conditioned-medium treatment and PBS washing. PYD content was normalized to the corresponding cell number determined using a hemocytometer. Cell-number-normalized values were expressed relative to the corresponding control mean, set to 1. For *in vivo* measurements, repair-site tendon tissues collected on postoperative day 28 underwent acid hydrolysis using 12 N HCl at 95°C for 24 h before ELISA. PYD content was normalized to tissue wet weight and expressed relative to the control mean where indicated. These measurements represent PYD content per cell or per unit tissue wet weight, rather than cross-link density per unit collagen.

### Soluble collagen assay

Soluble collagen was measured in culture supernatants collected after 72 h of PRF-conditioned-medium treatment. Supernatants were centrifuged to remove debris and analyzed using a soluble collagen assay kit (QuickZyme Biosciences, QZBCOL1-1). Results were normalized to the corresponding cell number determined using a hemocytometer and expressed relative to the control mean. The same normalization procedures were used for biochemical measurements in the inhibitor experiments.

#### Bulk RNA sequencing and gene expression analysis

Primary tenocytes were treated with PRF-conditioned medium for 24 h before RNA extraction. Total RNA was extracted using the RNeasy Mini Kit (Qiagen), and integrity was assessed using an Agilent Bioanalyzer. Samples with RNA integrity numbers greater than 7.0 were used. Libraries were prepared using the NEBNext Ultra II RNA Library Prep Kit and sequenced on an Illumina NovaSeq 6000 platform in paired-end mode. The sequencing service aligned reads to the rat reference genome (Rnor_6.0) using TopHat v2.1.1 (47). Gene-level counts from three control samples and three PRF-treated samples were reanalyzed using edgeR in R (48). Library composition was normalized using the trimmed mean of M-values (TMM) method (49). Differential expression was assessed using an unpaired two-group generalized linear model and quasi-likelihood F-tests across 11,598 retained genes (50). Sample-level donor pairing was unavailable and was therefore not included in the model. P values were adjusted using the Benjamini–Hochberg procedure. Differentially expressed genes (DEGs) were defined by an absolute log₂ fold change greater than 0.75 and a false discovery rate below 0.05. Sample-level counts per million (CPM) were calculated using TMM-normalized effective library sizes for expression visualization. Gene Ontology over-representation analysis was performed using the DAVID Functional Annotation Chart for the GOTERM_BP_DIRECT, GOTERM_CC_DIRECT, and GOTERM_MF_DIRECT categories (51). The input comprised all 1,717 DEGs, including upregulated and downregulated genes, with the tested-gene list as the reference background. Terms with Benjamini-adjusted P values below 0.05 were considered significant. Selected ECM-related terms were displayed as −log₁₀ of the adjusted P value. Because both expression directions were included, enrichment was interpreted as over-representation rather than pathway activation. Nine upregulated genes from the previously selected 12-gene ECM panel were displayed in Figure 4F.

### Single-cell RNA sequencing analysis

We reanalyzed public single-cell RNA-seq data from mouse Achilles tendon 14 days after sham surgery or punch injury (GSA CRA020509) (21). At the time of analysis initiation, the condition labels for the two sequencing runs were reversed in the GSA records. Correspondence with the authors confirmed that CRR1381665 and CRR1381666 corresponded to the sham and injured groups, respectively. The authors contacted GSA to request correction of the public metadata. Consistent with the confirmed labels, CRR1381666 exhibited features reported for the injured group in the original study, including elevated expression of *Acan*, *Col2a1*, *Tnc*, *Wnt16*, *Mki67*, and *Cdk1*, as well as enrichment of chondrocyte/tenocyte-like cells and macrophages. Accordingly, we assigned CRR1381665 to the sham group and CRR1381666 to the injured group in all analyses. Reads were aligned to GRCm39-2024-A with Cell Ranger 9.0.1, including intronic reads, and the filtered feature–barcode matrices were used. For quality control, cells with ≥300 detected genes, ≤10% mitochondrial UMIs and ≤15,000 UMIs were retained (the thresholds of the original study); Scrublet called no doublets. For preprocessing, counts were normalized to 10,000 UMIs per cell and log1p-transformed, and after selection of 3,000 highly variable genes and PCA, the libraries were integrated with Harmony using library as the batch. Because condition and library are identical, Harmony was used for clustering only; all expression analyses used uncorrected log-normalized values or raw counts. For cell-type annotation, all cells were first clustered with the Leiden algorithm (35 Harmony components; resolution 0.2; 15 clusters), and clusters were assigned to broad lineages from the mean expression and detection fraction of marker genes (**Supplementary Table S1**). Cells assigned to MSC/fibroblast or tenocyte/chondrocyte were then re-clustered as mesenchymal cells (30 Harmony components; resolution 0.3 chosen by comparing 11 resolutions with five random seeds each; 10 clusters) and visualized by UMAP. Five identity modules (CD26+ TSPC, *Apoe*+ progenitor, *Sema5a*+ progenitor, tenogenic and chondrogenic) and six contamination modules were scored with UCell (Bioconductor UCell 2.14.0; maxRank 1,500). Clusters were labeled without using condition labels, based on module positivity boundaries from Gaussian mixture models, marker expression and Wilcoxon differential expression, and the labels were frozen before any *Lox* analysis (**Supplementary Table S2**). *Lox*, *Tgfbr1*, *Tgfbr2*, *Smad2*, *Smad3*, *Col1a1*, *Col1a2*, and *Col3a1* were excluded from mesenchymal subtype annotation. *Col1a1* and *Col3a1* were included among the positive markers of the broad MSC/fibroblast lineage. Removing *Col1a1* and *Col3a1* from the broad markers changed neither the lineage assigned to any cluster nor the 10,189 cells selected as mesenchymal. The analysis population was defined from these frozen labels. This population (P1) comprised injured tenocytes (3,813 cells). For *Lox* detection, with *N_i_* the total and *k_i_* the *Lox* UMI count of cell *i*, *Lox* was considered detected when *k_i_ ≥* 1. In injured tenocytes, *Lox* detection was compared between cells grouped by *Scx* and *Tnmd* detection (≥1 UMI). Because sequencing depth differed between conditions, the probability that 2,000 UMIs drawn without replacement include *Lox*, 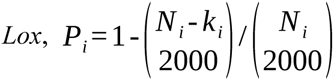 (hypergeometric), was averaged within each cell group (cells with *N_i_* < 2000 excluded). Because each condition was a single library, comparisons between conditions are descriptive and no P values were computed. To relate *Lox* to TGF-β/SMAD activity, we first described the dependence of *Lox* detection on depth by logistic regression on log total UMIs and mitochondrial fraction. As a depth-adjusted *Lox* measure, a negative binomial (NB2) model, *k_i_ ∼ NB* ( *μ_i_, α*) with log *μ_i_* = log *N_i_* + *β*_0_ + *β*_1_ *z* ( *p_mt, i_*), was fitted in P1, and its deviance residual *r_i_* = *sign*(*k_i_* - *μ̂_i_*)√*d_i_* was used, where *p_mt, i_* is the mitochondrial fraction, *z*(⋅) denotes standardization within the population and *d_i_* is the deviance of cell *i*. Pathway activities were estimated from uncorrected log-normalized expression with decoupler 1.9.0: PROGENy TGF-β (top 500 targets per pathway; multivariate linear model) and CollecTRI SMAD3 (univariate linear model; at least 5 targets). The human resources were converted to mouse genes with HCOP (support from ≥3 sources), complexes were not split, and *Lox* was removed from all networks. For each activity *A_i_*, we fitted *z*(*A_i_*) = *β*_0_ + *β*_1_ *z*(*r_i_*) + *β*_2_ *z*(log(1 + *N_i_*)) + *β*_3_ *z*(*p_mt, i_*) + *ε_i_* by OLS with HC3 standard errors, and report *β*_1_ as the standardized β; P values were adjusted by the Benjamini–Hochberg method. For display, cells in the top and bottom quartiles of *r_i_* were compared. Independently of the regression, *Lox*-detected and undetected cells were matched 1:1 without replacement on log total UMIs, log detected genes and mitochondrial fraction (greedy matching with calipers of 0.2 SD on the propensity-score logit and 0.5 SD on each covariate), and paired differences were tested with the Wilcoxon signed-rank test. To assess sensitivity to ambient RNA, we repeated the primary analysis using SoupX-corrected counts, retaining the same cells and annotations. In an exploratory analysis, we fitted the same models with each of 194 comparator genes in place of *Lox*. Comparator genes had detection rates within five percentage points of *Lox* (87.2%) in P1. For each activity, we report the percentage of comparator genes with a standardized β smaller than that of *Lox* (**Supplementary Table S3**). To relate *Lox* to extracellular matrix organization, we examined three levels: single genes, gene sets and a transcriptome-wide ranking. At the gene level, co-expression of *Lox* with *Col1a1*, *Col1a2* and *Col3a1* in P1 was estimated with CS-CORE on raw UMI counts (IRLS, with post-processing), with the total UMI count as sequencing depth; two-sided P values were computed from the CS-CORE test statistic with a normal approximation, and Benjamini–Hochberg q values across the three genes were reported (**Supplementary Figure 6D**). At the gene-set level, UCell scores for collagen fibril organization (GO:0030199) and extracellular matrix organization (GO:0030198) (GO Biological Process 2023, mouse; *Lox* removed) were analyzed with the regression above, using log(1+*G_i_*), where *G_i_* is the number of detected genes, instead of log(1+*N _i_*) as the depth covariate; P values were adjusted across the two GO terms by the Benjamini–Hochberg method (**Figure 6F**). For display, the scores were also shown for cells in the top and bottom quartiles of *r_i_* (**Supplementary Figure 6C**). At the transcriptome level, the log-normalized expression of each gene detected (≥1 UMI) in at least 5% of cells of the population (minimum 10; *Lox* excluded) was regressed on the same right-hand side, genes were ranked by *t_g_* = *β̂*_1_ / *SE_HC_*_3_(*β̂*_1_), and the same two GO terms were tested by preranked GSEA (gseapy 1.1.10; 10,000 permutations; set size 10–5,000); nominal permutation P values (lower bound 1/10,001) were adjusted across the two GO terms by the Benjamini–Hochberg method (**Supplementary Table S4**). The gene-set analyses were repeated after removing all collagen genes (gene symbols beginning with Col followed by a digit) from both GO sets (**Supplementary Table S4**).

### Statistical analysis

Statistical analyses and graph preparation were performed using GraphPad Prism 11.1.0 (GraphPad Software), except for RNA-seq and GO analyses, which were performed as described above. Data are presented as mean ± SD. Two-group comparisons were analyzed using unpaired, two-tailed Student’s t-tests, except for Figure 3L, which was analyzed using an unpaired, two-tailed Welch’s t-test. Mechanical outcomes in Figure 2F, hydroxyproline immunohistochemistry in Figure 4C, and tendon cross-sectional area in Supplementary Figure 3B were compared between groups separately at each time point using unpaired, two-tailed Student’s t-tests without multiplicity correction. Time-course outcomes involving treatment group and postoperative time were analyzed using ordinary two-way ANOVA with two variables as factors, followed by Šídák’s multiple-comparisons test, except for Supplementary Figure 7C–E, which used Tukey’s multiple-comparisons test to compare treatment groups within each time point. Supplementary Figure 4B was analyzed using unpaired, two-tailed Student’s t-tests. Repeated-measures ANOVA was not performed because complete longitudinal measurements from the same animals were not available. Comparisons among three or more groups at a single time point were analyzed using one-way ANOVA followed by Tukey’s multiple-comparisons test, except for the day-7 comparison in Figure 1F, which used Dunnett’s test with PRF as the reference group. The nine PRF-versus-other-group comparisons in Figure 1F were treated as one family. No day-1 or day-4 comparisons are displayed in Figure 1F. Figure 1G was analyzed using ordinary one-way ANOVA followed by Dunnett’s multiple-comparisons test, with Con as the reference group and the four comparisons treated as one family. Figure 1H was analyzed using the Kruskal–Wallis test followed by Dunn’s multiple-comparisons test, with day 1 as the reference and the three comparisons treated as one family. P < 0.05 was considered statistically significant. Multiplicity-adjusted P values are reported for the specified post hoc comparisons. Exact P values are reported where available; values below 0.0001 are reported as P < 0.0001. Unless otherwise specified, in vivo experiments used five animals per group per time point. Exact sample sizes and experiment-specific tests are provided in the figure legends. Each animal contributed one value per outcome at each assessment time. For image-based measurements, three fields per animal or well were averaged where applicable. Whole-region measurements of PRF persistence, tendon length, Alcian blue-positive area, hydroxyproline-positive area, and Sirius red endpoints were obtained once per specimen. For in vitro assays, n denotes treated wells or samples in the experiment shown unless independent experiments or donors are explicitly identified. Repeated measurements or fields from the same sample were not counted as additional biological replicates. No statistical method was used to predetermine sample size. No formal normality test was performed because the small sample sizes limited assessment of distributional assumptions.

## Acknowledgements

This work was supported by grants from the Japan Sports Medicine Foundation, JSPS KAKENHI Grant-in-Aid for Early-Career Scientists (Grant Numbers 20K18029, 22K16741, and 21K15417), and the Nakatomi Foundation. We thank Samantha Morris for supervising the single-cell RNA-sequencing analysis performed by Naoto Yamaguchi.

## Author contributions

Y.S., A.N., and D.K. designed the study. Y.S., D.K., K.Y., and Y.F. performed the experiments. T.I. contributed to staining experiments, and K.C. contributed to immunoblotting and cell-based experiments. Y.S., D.K., and K.M. analyzed the data. N.Y. performed the single-cell RNA-sequencing analysis. M.Hi. and K.Mi. developed and provided the mechanical testing system. A.S., K.Ya., and M.H. supervised the study. Y.S. wrote the manuscript, which A.K. critically reviewed.

## Competing interests

The authors declare no competing interests.

## Data availability statement

The raw and processed bulk RNA-seq data have been deposited in the NCBI Gene Expression Omnibus (GEO) under accession number GSE358783. The mouse Achilles tendon single-cell RNA-seq data reanalyzed in this study were obtained from the Genome Sequence Archive (GSA) under accession number CRA020509. All other data supporting the findings of this study are available from the corresponding author upon reasonable request.

## Notes

https://ngdc.cncb.ac.cn/gsa/browse/CRA020509

https://www.ncbi.nlm.nih.gov/geo/query/acc.cgi?acc=GSE358783

### Competing Interest Statement

The authors have declared no competing interest.

### Summary of Updates

The Data Availability statement now includes GEO accession number GSE358783 for the bulk RNA sequencing data generated in this study. A link to the GEO record has also been added to the External Data section.

