## Supplementary Materials for "Platelet-rich fibrin promotes tendon matrix remodeling with enhanced lysyl oxidase activity and collagen maturation"

**Supplementary Figure 1. Preparation of PRF and PRF-conditioned medium, and isolation and characterization of tendon-derived cells.**

(A) Schematic illustration of platelet-rich fibrin (PRF) preparation. Whole blood (1.5 mL) collected by cardiac puncture without anticoagulant was centrifuged at 800 × g for 10 min at room temperature to separate the platelet-poor plasma (PPP), PRF, and red blood cell (RBC) layers. The PRF clot was isolated and compressed with sterile gauze to prepare a PRF membrane. (B) Schematic illustration of PRF-conditioned medium preparation for subsequent in vitro mechanistic experiments. PRF prepared from 1.5 mL of whole blood was incubated in 1.25 mL of DMEM containing 0.5% fetal bovine serum (FBS) at 37°C for 7 days. The collected medium was centrifuged, filtered, and added to fresh culture medium at a final concentration of 60 µL/mL. (C) Schematic illustration of primary tendon-derived cell isolation from rat Achilles tendons by mincing and digestion with 0.2% collagenase type I for 2 h at 37°C, followed by culture. (D) Representative tenomodulin immunofluorescence image of the isolated tendon-derived cells. Tenomodulin, green; Hoechst-stained nuclei, blue. Scale bar: 200 µm (D).

**Supplementary Figure 2. Anatomical overview of the rat Achilles tendon injury model and persistence of implanted PRF.**

(A) Representative longitudinal H&E-stained section of the intact gastrocnemius–soleus–Achilles tendon–calcaneus complex. The dashed line indicates the longitudinal axis of the Achilles tendon. (B) Representative longitudinal H&E-stained section of an injured Achilles tendon. The shaded region indicates the 4-mm gap between the transected tendon ends, approximately 4 mm proximal to the calcaneal insertion. (C) Schematic illustration of PRF placement at the Achilles tendon injury site. (D) Representative H&E-stained overview images (upper) and enlarged repair-region images (lower) on postoperative days 1, 4, 7, and 14 after PRF implantation. Dotted outlines indicate residual PRF material. Images in (D) are representative of five independent rats per time point. Residual PRF was not detected histologically in any of the five rats on day 14. Scale bars: 5 mm (A, B) and 2 mm (D, upper and lower).

**Supplementary Figure 3. Additional analyses of macrophage-associated responses and tendon morphology.**

(A) CD68-positive and MRC1/CD206-positive cell counts within the repair region on postoperative days 1, 4, 7, 14, 28, and 42. (B) Achilles tendon cross-sectional area on postoperative days 14 and 28, calculated as $(\pi/4)$ × width × thickness using measurements obtained before tensile testing. (C) Representative whole-region H&E-stained sections of an intact Achilles tendon and injured Achilles tendons from control and PRF-treated groups on postoperative day 14. Dotted lines indicate the distance from the gastrocnemius musculotendinous junction to the calcaneal insertion used for tendon-length assessment.

Data are presented as mean ± SD. For (A) and (B), n = 5 independent animals per group per time point. Cell counts from three fields were averaged to obtain one value per animal in (A). Statistical analyses used ordinary two-way ANOVA followed by Šídák’s multiple-comparisons test for (A) and separate unpaired, two-tailed Student’s t-tests at each time point without multiplicity correction for (B). Scale bar: 5 mm (C).

**Supplementary Figure 4. Effects of PRF-conditioned medium on collagen type I and III expression in tenocytes.**

(A) Representative immunoblots of collagen type I (COL1) and type III (COL3) in primary tenocytes after 72 h of treatment with PRF-conditioned medium. (B) Quantification of COL1 and COL3 protein levels normalized to β-actin. For display, the normalized values for each protein were scaled to the corresponding control mean, set to 1.

Data are presented as mean ± SD. n = 3 independently treated samples per group in the experiment shown. Statistical analyses used unpaired, two-tailed Student’s t-tests for (B).

**Supplementary Figure 5. Cell-type annotation and *Lox* expression in sham and injured mouse Achilles tendons.**

**(A)** Expression of annotation marker genes by cell type (color, z-scored mean expression; size, percentage of cells with detected expression). (B) *Lox* detection in injured tenocytes grouped by *Scx* and *Tnmd* detection. The dashed line indicates the percentage of *Lox*-detected cells among all injured tenocytes (87.2%). Marker-positive categories overlap. (C) Percentage of *Lox*-detected tenocytes in sham and injured tendons, observed and after down-sampling to 2,000 UMIs per cell. (D) Percentage of *Lox*-detected cells in four mesenchymal cell types in sham and injured tendons (left) and *Lox* expression in these cell types in injured tendons (right). Sham, navy; injured, gold in the bars in (C) and (D).

*Lox*, *Scx* and *Tnmd* were considered detected at ≥1 raw UMI. In (C), cells with <2,000 total UMIs were excluded from the down-sampled analysis. Violins show the median and quartiles. n denotes cells. Each condition is represented by a single library; comparisons between conditions are descriptive.

**Supplementary Figure 6. Supporting analyses of *Lox* expression and its association with TGF-β activity and collagen organization in injured tenocytes.**

(A) Dependence of *Lox* detection on sequencing depth (left; dots, total-UMI deciles; gold line, logistic fit at the median mitochondrial fraction) and the negative binomial deviance residual used as the depth-adjusted *Lox* measure plotted against sequencing depth (right; gold line, LOWESS;

dashed line, zero residual). Spearman’s $\rho$ is indicated. (B) PROGENy TGF-β activity in cells in the bottom (Q1) and top (Q4) quartiles of the *Lox* residual. (C) UCell scores for GO collagen fibril organization and extracellular matrix organization in the same quartile groups. Light blue, Q1; gold, Q4 in (B) and (C). (D) CS-CORE co-expression of *Lox* with *Col1a1*, *Col1a2* and *Col3a1*. Numbers indicate CS-CORE estimates and Benjamini–Hochberg q values.

All analyses were performed in injured tenocytes (P1; n = 3,813 cells) from a single library. In (B), violins show the distribution, with the median and interquartile range indicated. Box plots in (C) show the median and interquartile range, with whiskers at 1.5 × the interquartile range. The Q1/Q4 comparisons in (B) and (C) are for visualization. q values in (D) describe within-sample, cell-level associations.

**Supplementary Figure 7. Comparison of collagen fiber organization and birefringence patterns after FC or PRF treatment.**

(A) Representative polarized-light images of Sirius red-stained injured Achilles tendon sections on postoperative days 14 and 28 in control (Con), fibrin clot (FC), and platelet-rich fibrin (PRF) groups. (B) Collagen fiber angular dispersion, with lower values indicating greater alignment. (C, D) Yellow–orange and green birefringent areas, respectively, expressed as percentages of the repair-region ROI and operationally designated as “mature” (yellow–orange) and “immature” (green) collagen areas. (E) Mature area index, calculated as $100 \times A\_Y/(A\_Y + A\_G)$, where $A\_Y$ and $A\_G$ are the yellow–orange and green birefringent areas, respectively.

Data are presented as mean ± SD. n = 5 independent animals per group per time point. Each point represents one animal, with one whole-region measurement obtained per specimen. For (B–E), statistical analyses used ordinary two-way ANOVA with treatment group and postoperative time as factors, followed by Šídák’s multiple-comparisons test for (B) and Tukey’s multiple-comparisons test for (C–E), comparing treatment groups within each time point. P values are adjusted for the corresponding multiple comparisons. Scale bar: 1 mm (A).

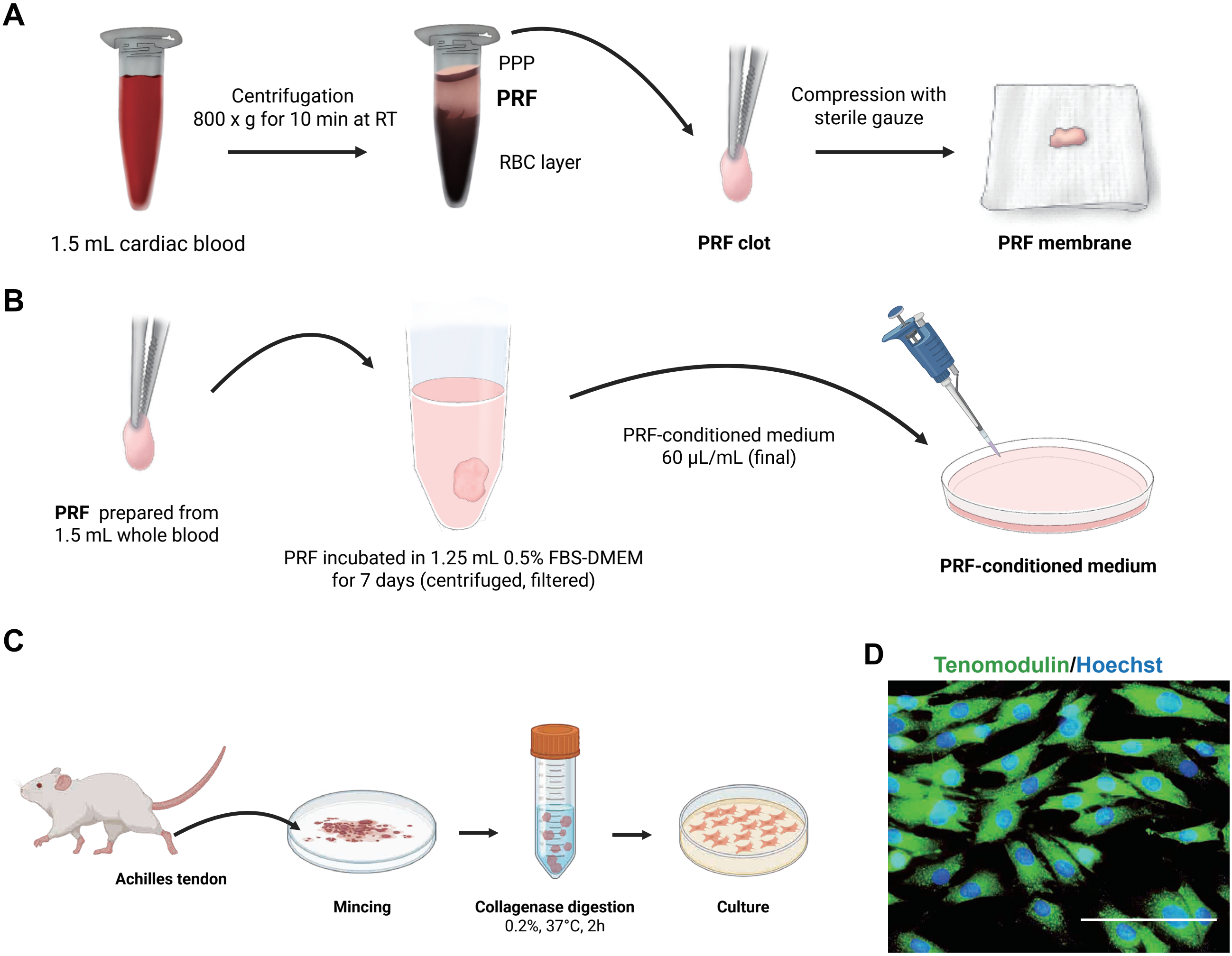

A
1.5 mL cardiac blood
Centrifugation
800 x g for 10 min at RT
PPP
**PRF**
RBC layer
**PRF clot**
Compression with
sterile gauze
**PRF membrane**
B
**PRF** prepared from
1.5 mL whole blood
PRF incubated in 1.25 mL 0.5% FBS-DMEM
for 7 days (centrifuged, filtered)
PRF-conditioned medium
60 µL/mL (final)
**PRF-conditioned medium**
C
**Achilles tendon**
**Mincing**
**Collagenase digestion**
0.2%, 37°C, 2h
**Culture**
D
Tenomodulin/Hoechst

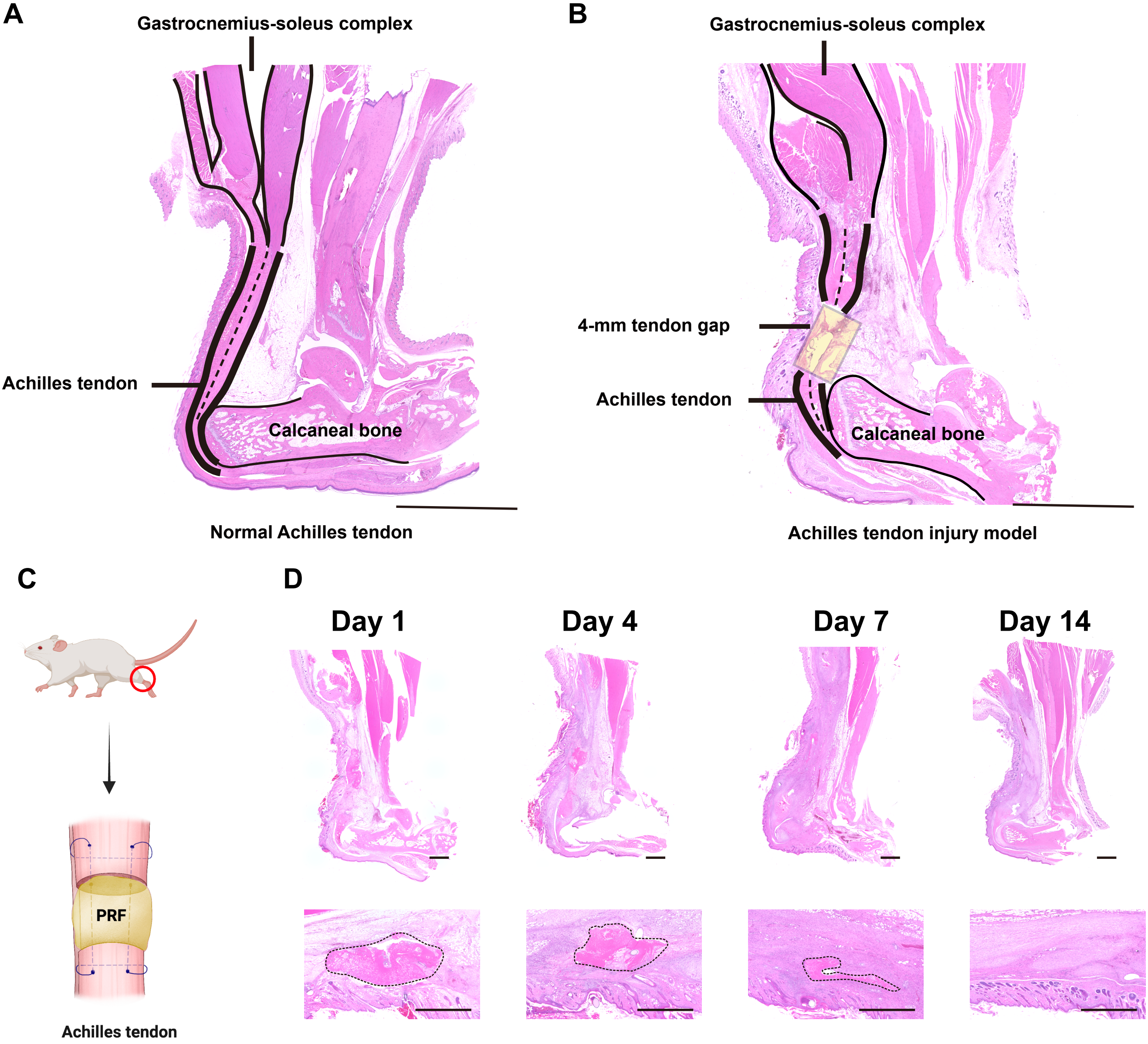

A
Gastrocnemius-soleus complex
Achilles tendon
Calcaneal bone
Normal Achilles tendon
B
Gastrocnemius-soleus complex
4-mm tendon gap
Achilles tendon
Calcaneal bone
Achilles tendon injury model
C
PRF
Achilles tendon
D
Day 1
Day 4
Day 7
Day 14

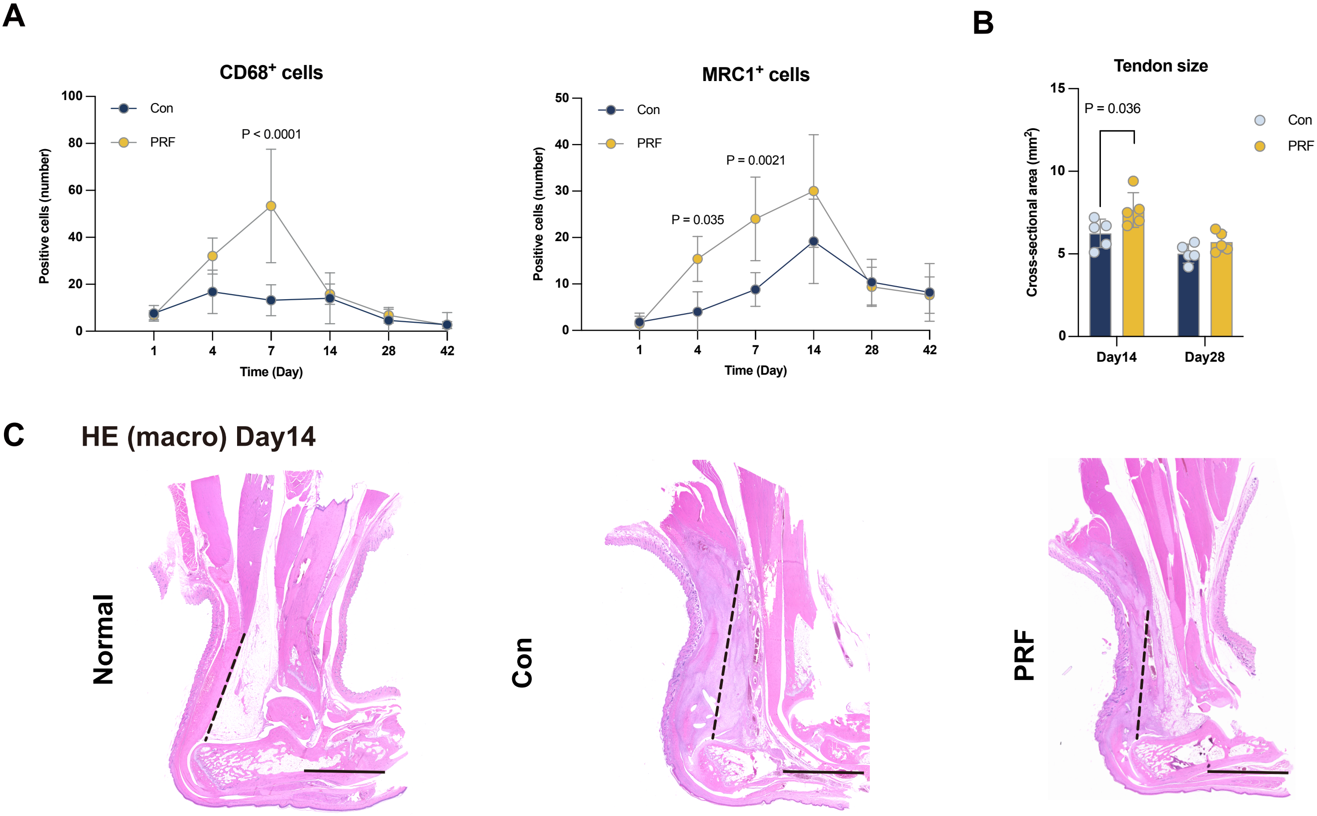

A
CD68$^{+}$ cells
Positive cells (number)
100
80
60
40
20
0
Con
PRF
P < 0.0001
1
4
7
14
28
42
Time (Day)
MRC1$^{+}$ cells
Positive cells (number)
50
40
30
20
10
0
Con
PRF
P = 0.035
P = 0.0021
1
4
7
14
28
42
Time (Day)
B
Tendon size
Cross-sectional area (mm$^{2}$)
15
10
5
0
P = 0.036
Con
PRF
Day14
Day28
C
HE (macro) Day14
Normal
Con
PRF

**A**

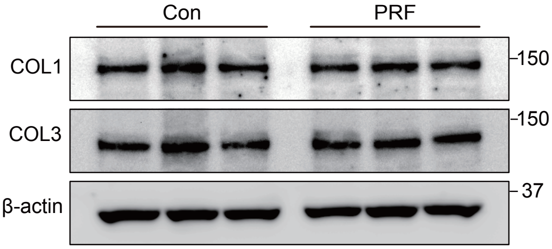

Con
PRF
COL1
150
COL3
150
β-actin
37


**B**

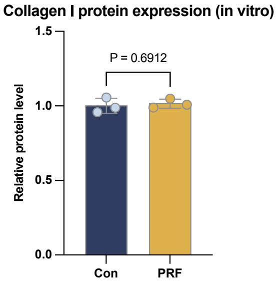

Collagen I protein expression (in vitro)
Relative protein level
1.5
1.0
0.5
0.0
P = 0.6912
Con
PRF


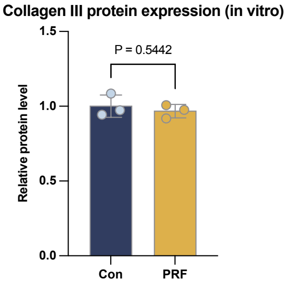

Collagen III protein expression (in vitro)
Relative protein level
1.5
1.0
0.5
0.0
P = 0.5442
Con
PRF

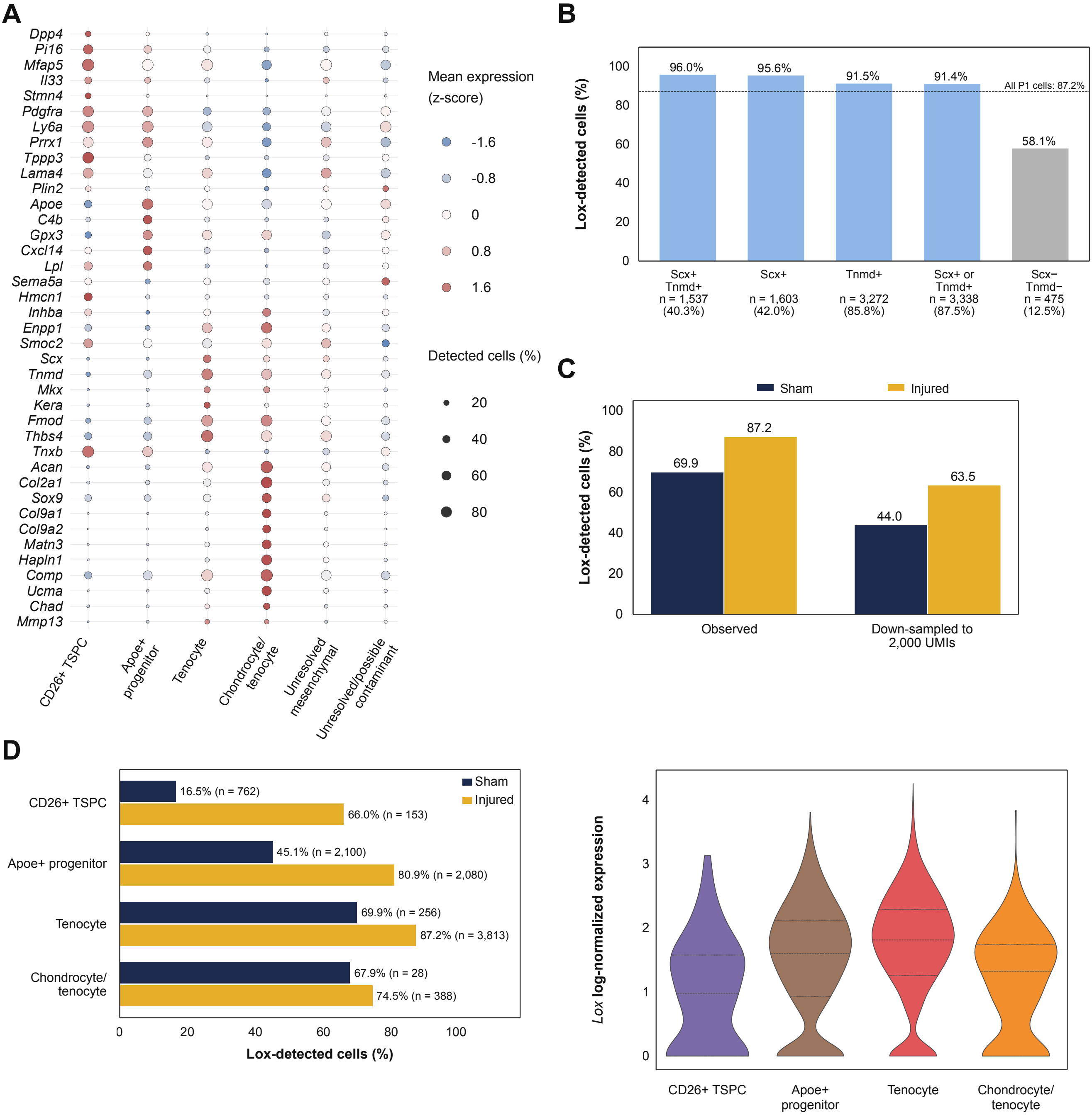


A
Dpp4
Pi16
Mfap5
Il33
Stmn4
Pdgfra
Ly6a
Prrx1
Tppp3
Lama4
Plin2
Apoe
C4b
Gpx3
Cxcl14
Lpl
Sema5a
Hmcn1
Inhba
Enpp1
Smoc2
Scx
Tnmd
Mkx
Kera
Fmod
Thbs4
Tnxb
Acan
Col2a1
Sox9
Col9a1
Col9a2
Matn3
Hapln1
Comp
Ucma
Chad
Mmp13
CD26+ TSPC
Apoe+ progenitor
Tenocyte
Chondrocyte/ tenocyte
Unresolved mesenchymal
Unresolved/possible contaminant
Mean expression (z-score)
-1.6
-0.8
0
0.8
1.6
Detected cells (%)
20
40
60
80
B
Lox-detected cells (%)
100
80
60
40
20
0
96.0%
95.6%
91.5%
91.4%
58.1%
All P1 cells: 87.2%
Scx+ Tnmd+ n = 1,537 (40.3%)
Scx+ n = 1,603 (42.0%)
Tnmd+ n = 3,272 (85.8%)
Scx+ or Tnmd+ n = 3,338 (87.5%)
Scx− Tnmd− n = 475 (12.5%)
C
Sham
Injured
Lox-detected cells (%)
100
80
60
40
20
0
69.9
87.2
44.0
63.5
Observed
Down-sampled to 2,000 UMIs
D
Sham
Injured
CD26+ TSPC
16.5% (n = 762)
66.0% (n = 153)
Apoe+ progenitor
45.1% (n = 2,100)
80.9% (n = 2,080)
Tenocyte
69.9% (n = 256)
87.2% (n = 3,813)
Chondrocyte/ tenocyte
67.9% (n = 28)
74.5% (n = 388)
0
20
40
60
80
100
Lox-detected cells (%)
Lox log-normalized expression
4
3
2
1
0
CD26+ TSPC
Apoe+ progenitor
Tenocyte
Chondrocyte/ tenocyte

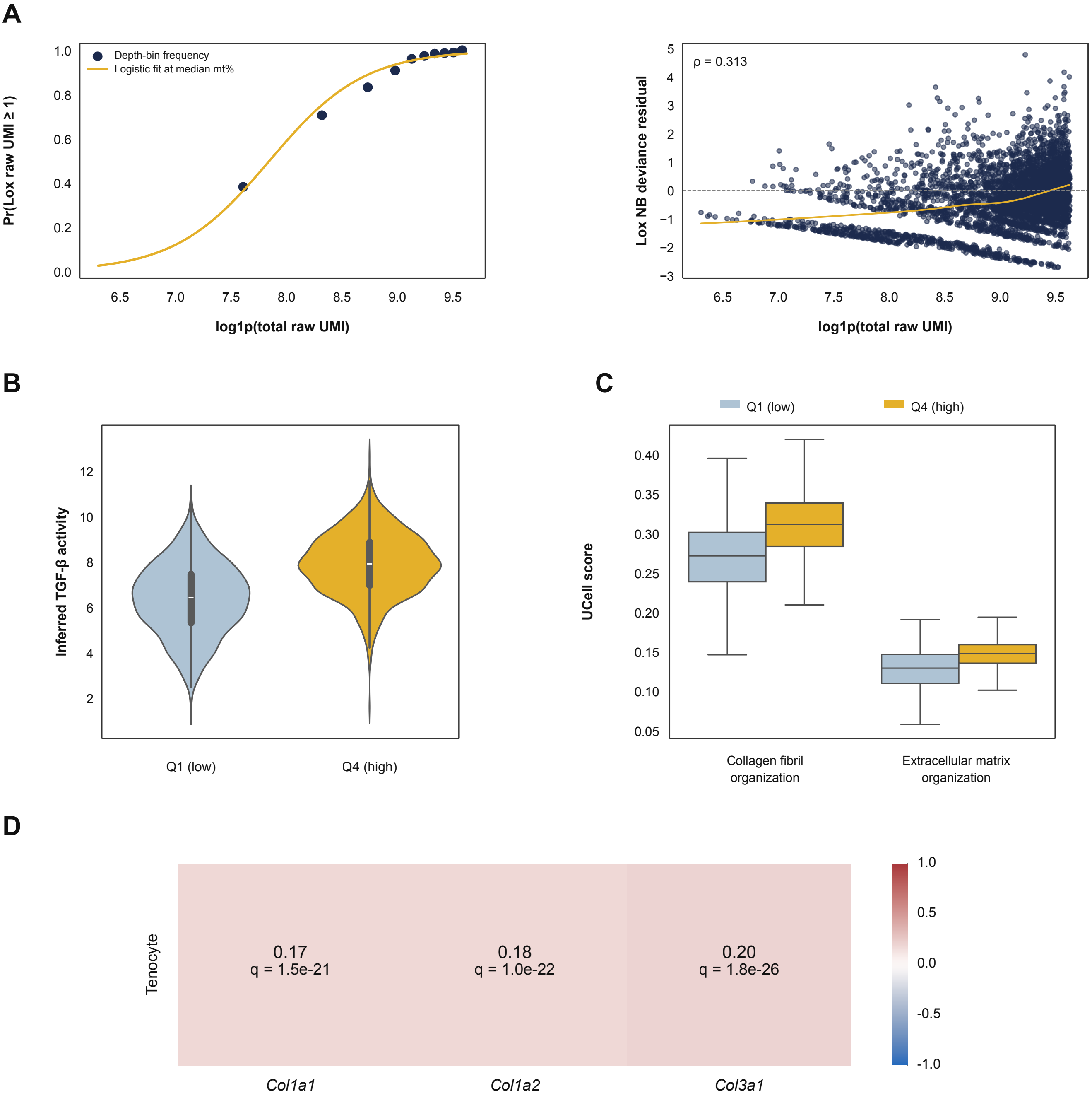

A
Depth-bin frequency
Logistic fit at median mt%
Pr(Lox raw UMI ≥ 1)
1.0
0.8
0.6
0.4
0.2
0.0
6.5 7.0 7.5 8.0 8.5 9.0 9.5
log1p(total raw UMI)
ρ = 0.313
Lox NB deviance residual
5
4
3
2
1
0
−1
−2
−3
6.5 7.0 7.5 8.0 8.5 9.0 9.5
log1p(total raw UMI)
B
Inferred TGF-β activity
12
10
8
6
4
2
Q1 (low)
Q4 (high)
C
Q1 (low)
Q4 (high)
UCell score
0.40
0.35
0.30
0.25
0.20
0.15
0.10
0.05
Collagen fibril organization
Extracellular matrix organization
D
Tenocyte
0.17
q = 1.5e-21
0.18
q = 1.0e-22
0.20
q = 1.8e-26
Col1a1
Col1a2
Col3a1
1.0
0.5
0.0
-0.5
-1.0

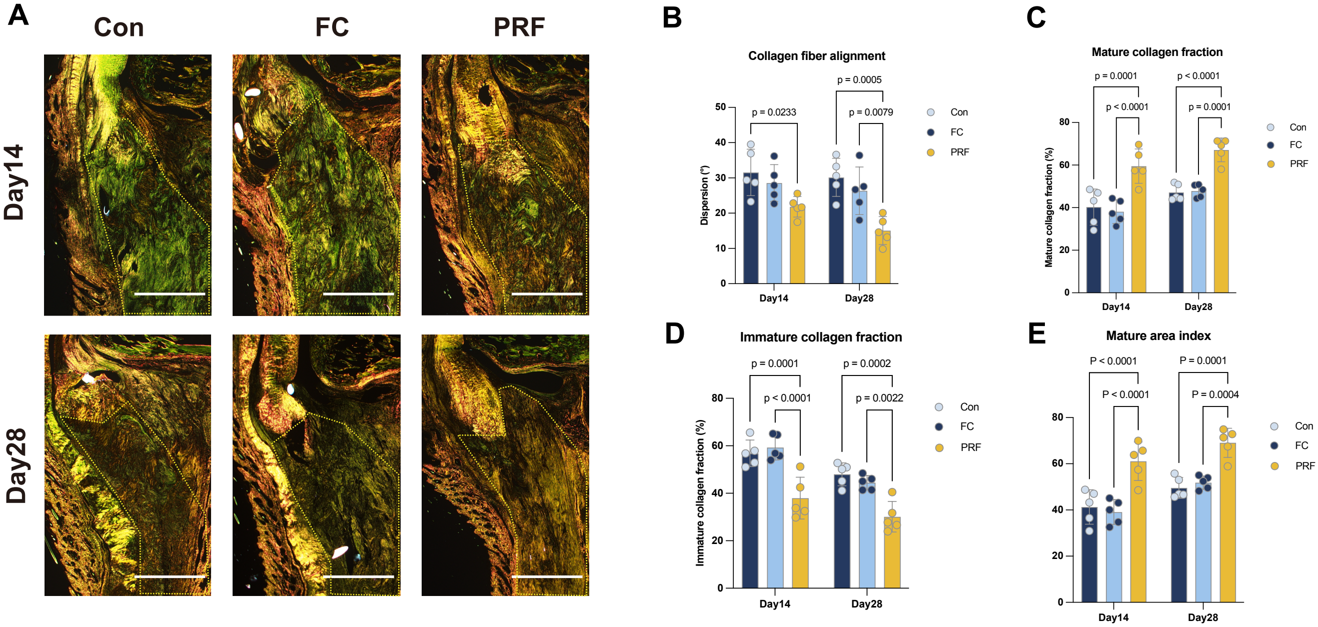

A
Con
FC
PRF
Day14
Day28
B
Collagen fiber alignment
Dispersion (°)
0
10
20
30
40
50
p = 0.0233
p = 0.0005
p = 0.0079
Day14
Day28
Con
FC
PRF
C
Mature collagen fraction
Mature collagen fraction (%)
0
20
40
60
80
p = 0.0001
p < 0.0001
p < 0.0001
p = 0.0001
Day14
Day28
Con
FC
PRF
D
Immature collagen fraction
Immature collagen fraction (%)
0
20
40
60
80
p = 0.0001
p < 0.0001
p = 0.0002
p = 0.0022
Day14
Day28
Con
FC
PRF
E
Mature area index
0
20
40
60
80
P < 0.0001
P < 0.0001
P = 0.0001
P = 0.0004
Day14
Day28
Con
FC
PRF

### Supplementary Table S1

#### Gene sets used for cell annotation

Marker sets used for broad cell classification and UCell scoring of mesenchymal populations.

##### A Broad cell classes assessed using cluster level marker scores

| Cell class | Positive markers | Negative markers |
| --- | --- | --- |
| MSC/fibroblast | *Prrx1*, *Pdgfra*, *Ly6a*, *Dcn*, *Lum*, *Col1a1*, *Col3a1* | *Ptprc*, *Pecam1*, *Epcam*, *Rgs5*, *Myh11* |
| Tenocyte/chondrocyte | *Scx*, *Mkx*, *Tnmd*, *Fmod*, *Acan*, *Col2a1*, *Comp* | *Ptprc*, *Pecam1*, *Epcam*, *Rgs5* |
| Endothelial cell | *Pecam1*, *Cdh5*, *Kdr*, *Emcn*, *Klf2*, *Ptprb* | *Ptprc*, *Epcam*, *Col2a1* |
| Lymphatic endothelial cell | *Prox1*, *Lyve1*, *Flt4*, *Ccl21a*, *Pdpn*, *Mmrn1* | *Ptprc*, *Epcam*, *Col2a1* |
| Pericyte | *Rgs5*, *Pdgfrb*, *Cspg4*, *Notch3*, *Abcc9* | *Ptprc*, *Epcam*, *Pecam1* |
| Smooth muscle cell | *Acta2*, *Tagln*, *Myh11*, *Myl9*, *Mylk*, *Tpm2* | *Ptprc*, *Epcam*, *Pecam1* |
| Monocyte/macrophage | *Ptprc*, *Lyz2*, *Adgre1*, *C1qa*, *C1qb*, *Csf1r*, *Mrc1* | *Epcam*, *Pecam1*, *Scx* |
| Lymphocyte/NK cell | *Ptprc*, *Cd3d*, *Cd3e*, *Nkg7*, *Cd79a*, *Ms4a1* | *Lyz2*, *Epcam*, *Pecam1* |
| Granulocyte | *Ptprc*, *S100a8*, *S100a9*, *Retnlg*, *Csf3r*, *Ly6g* | *Epcam*, *Pecam1*, *Scx* |
| Epithelial cell | *Epcam*, *Krt8*, *Krt18*, *Krt19*, *Krt14*, *Dsp*, *Cdh1* | *Ptprc*, *Pecam1*, *Pdgfra*, *Scx* |
| Myocyte/muscle stem cell | *Pax7*, *Myod1*, *Myog*, *Des*, *Dmd*, *Ttn*, *Ckm* | *Ptprc*, *Epcam*, *Pecam1* |
| Glial/Schwann cell | *Plp1*, *S100b*, *Sox10*, *Mpz*, *Cdh19*, *Sox2* | *Ptprc*, *Epcam*, *Pecam1* |

Abbreviations: MSC, mesenchymal stromal/stem cell; NK, natural killer cell.

### Supplementary Table S1 continued

#### Gene sets used for cell annotation

##### B UCell gene modules for mesenchymal cell annotation

| Module | Genes |
| --- | --- |
| CD26+ TSPC | *Dpp4*, *Pi16*, *Mfap5*, *Il33*, *Stmn4*, *Pdgfra*, *Ly6a*, *Prrx1*, *Tppp3*, *Lama4*, *Plin2* |
| *Apoe*+ progenitor | *Apoe*, *C4b*, *Gpx3*, *Cxcl14*, *Lpl*, *Pdgfra*, *Ly6a*, *Prrx1* |
| *Sema5a*+ progenitor | *Sema5a*, *Hmcn1*, *Inhba*, *Enpp1*, *Smoc2*, *Pdgfra*, *Ly6a*, *Prrx1* |
| Tenogenic | *Scx*, *Tnmd*, *Mkx*, *Kera*, *Fmod*, *Thbs4*, *Tnxb* |
| Chondrogenic | *Acan*, *Col2a1*, *Sox9*, *Col9a1*, *Col9a2*, *Matn3*, *Hapln1*, *Comp*, *Ucma*, *Chad*, *Mmp13* |
| Potential contamination: immune cells | *Ptprc*, *Lyz2*, *Tyrobp*, *C1qa*, *C1qb* |
| Potential contamination: endothelial cells | *Pecam1*, *Vwf*, *Kdr*, *Emcn*, *Cdh5* |
| Potential contamination: pericytes | *Pdgfrb*, *Rgs5*, *Cspg4*, *Mcam* |
| Potential contamination: smooth muscle cells | *Acta2*, *Tagln*, *Myh11* |
| Potential contamination: muscle cells | *Des*, *Ttn*, *Myod1*, *Myog* |
| Potential contamination: Schwann/glial cells | *Sox10*, *S100b*, *Plp1*, *Mpz* |

*Lox*, *Tgfbr1*, *Tgfbr2*, *Smad2*, *Smad3*, *Col1a1*, *Col1a2*, and *Col3a1* were excluded from mesenchymal subtype annotation. *Col1a1* and *Col3a1* were included among the positive markers of the broad MSC/fibroblast lineage. Removing *Col1a1* and *Col3a1* from the broad markers changed neither the lineage assigned to any cluster nor the 10,189 cells selected as mesenchymal.

Abbreviation: TSPC, tendon stem/progenitor cell. Gene symbols are italicized.

### Supplementary Table S2

#### Annotation of mesenchymal cell clusters

Cluster assignments, supporting marker evidence, and cell counts in sham and injured tendons.

| Cluster | Supporting evidence | Assigned cell type | Sham (cells) | Injured (cells) |
|---|---|---|---|---|
| 0 | Tenogenic module: 0.378 | Tenocyte | 163 | 3,784 |
| 7 | Tenogenic module: 0.539 | Tenocyte | 93 | 29 |
| 1 | *Apoe*+ progenitor module: 0.436 | *Apoe*+ progenitor | 1,798 | 1,821 |
| 3 | *Apoe*+ progenitor module: 0.336 (near the threshold) | *Apoe*+ progenitor | 302 | 259 |
| 2 | CD26+ TSPC module: 0.346 | CD26+ TSPC | 762 | 153 |
| 4 | Tenogenic module: 0.284; chondrogenic module: 0.389 | Chondrocyte/tenocyte | 28 | 388 |
| 5 | Proliferation and contractile programs | Unresolved mesenchymal | 15 | 206 |
| 8 | *Gpc3*, *Cpe*, *Smoc2* | Unresolved mesenchymal | 49 | 48 |
| 6 | Endothelial markers | Possible contaminant (excluded) | 156 | 58 |
| 9 | Immune markers | Possible contaminant (excluded) | 5 | 72 |

UCell values are cluster medians. GMM-derived positivity thresholds were 0.241 for the CD26+ TSPC module, 0.342 for the *Apoe*+ progenitor module, 0.265 for the tenogenic module, and 0.166 for the chondrogenic module. No threshold was assigned to the *Sema5a*+ progenitor module because the score distribution was unimodal ($\Delta BIC = +8.8$).

Abbreviations: GMM, Gaussian mixture model; BIC, Bayesian information criterion; TSPC, tendon stem/progenitor cell.

### Supplementary Table S3

#### Robustness of the associations of *Lox* with TGF-β and SMAD3 activity

Analyses were performed in injured tenocytes (P1; 3,813 cells).

| Analysis | Statistic | PROGENy<br>TGF-β | CollecTRI<br>SMAD3 |
| --- | --- | --- | --- |
| Primary analysis adjusted for sequencing depth and mitochondrial fraction | Standardized β | 0.22<br>(0.19–0.24) | 0.21<br>(0.18–0.23) |
| Without sequencing depth and mitochondrial covariates | Standardized β | 0.36<br>(0.33–0.39) | 0.38<br>(0.35–0.41) |
| Matching for sequencing depth and cell quality (385 pairs) | Paired effect size $d_z$ | 0.23<br>FDR $1.2 \times 10^{-5}$ | 0.27<br>FDR $1.1 \times 10^{-6}$ |
| Primary analysis using SoupX-corrected counts | Standardized β | 0.22<br>(0.19–0.24) | 0.21<br>(0.18–0.23) |
| Comparison with 194 genes matched for detection rate | Percentile (%) | 99.0 | 99.5 |

Regression analyses. Values are standardized β coefficients, with 95% confidence intervals in parentheses. Each coefficient represents the change in inferred activity, in SD units, per 1-SD increase in the *Lox* negative binomial deviance residual. Models used ordinary least squares with HC3 heteroskedasticity-robust standard errors. Primary covariates were z[log(1 + total UMI count)] and z(mitochondrial fraction). FDR-adjusted P values were $< 10^{-45}$ for all regression entries.

Matched analysis. *Lox*-detected and *Lox*-undetected cells were matched 1:1 on log(1 + total UMI count), log(1 + number of detected genes), and mitochondrial fraction. Paired effect sizes ($d_z$) and Benjamini–Hochberg FDR-adjusted P values from Wilcoxon signed-rank tests are shown.

Ambient RNA correction. The primary analysis was repeated using SoupX-corrected counts, retaining the same cells and annotations.

Detection-matched genes. Comparator genes had detection rates within 5 percentage points of *Lox* (87.2%) in P1. PROGENy TGF-β targets, CollecTRI SMAD2/3/4 targets, and mitochondrial and ribosomal genes were excluded. The same model was fitted after replacing *Lox* with each comparator gene. Percentiles indicate the percentage of comparator genes with a smaller β than *Lox*. This analysis was exploratory and was not prespecified.

Analyses describe cell-level associations within a single injured-tendon library; the cell counts do not represent independent biological replicates. Abbreviations: SD, standard deviation; UMI, unique molecular identifier; FDR, false discovery rate; z, standardization to a z-score.

### Supplementary Table S4

#### Associations of *Lox* with collagen fibril and extracellular matrix organization after exclusion of structural collagen genes

Analyses were performed in injured tenocytes (P1; 3,813 cells).

| Measure | Collagen fibril organization<br>GO:0030199 | Extracellular matrix organization<br>GO:0030198 |
| --- | --- | --- |
| Number of genes in the UCell set<br>Full set → structural collagen genes excluded | 41 → 28 | 168 → 134 |
| Standardized β<br>Full gene set | 0.18 (0.15–0.21)<br>FDR $1.8 \times 10^{-35}$ | 0.13 (0.11–0.16)<br>FDR $6.6 \times 10^{-23}$ |
| Standardized β<br>Structural collagen genes excluded | 0.18 (0.15–0.21)<br>FDR $1.2 \times 10^{-31}$ | 0.09 (0.06–0.12)<br>FDR $4.0 \times 10^{-10}$ |
| GSEA normalized enrichment score<br>Full gene set | 2.48<br>FDR $\leq 1.0 \times 10^{-4}$ | 2.16<br>FDR $\leq 1.0 \times 10^{-4}$ |
| GSEA normalized enrichment score<br>Structural collagen genes excluded | 2.11<br>FDR $1.2 \times 10^{-3}$ | 1.73<br>FDR $1.7 \times 10^{-3}$ |
| Leading-edge genes<br>Structural collagen genes excluded | *Serpinh1*, *Scx*, *Crtap*, *Colgalt1*, *Loxl1*, *P3h4*, *Plod3*, *Loxl2*, *Tgfb2*, *Cyp1b1*, *Bmp1*, *Pxdn* | *Ccdc80*, *Postn*, *Serpinh1*, *Eln*, *Scx*, *Crtap*, *Colgalt1*, *Creb3l1*, *Loxl1*, *Adam15*, *Nid1*, *P3h4*, *Lamc1*, *Plod3*, *Loxl2*, *Tgfb1*, *Gas6*, *Capg*, *Adamts5*, *Tgfb2*, *Cyp1b1*, *Has1*, *Bmp1*, *Adamts16*, *Pxdn*, *Smoc2* |

Gene sets. Mouse gene sets from GO Biological Process 2023 were used, with *Lox* removed from all sets. Structural collagen genes were defined as genes whose symbols begin with Col immediately followed by a digit. The full and reduced gene sets were compared as indicated.

UCell analyses. UCell scores (Bioconductor UCell version 2.14.0) were regressed on the *Lox* residual, z[log(1 + number of detected genes)], and z(mitochondrial fraction), using ordinary least squares with HC3 heteroskedasticity-robust standard errors. Values are standardized β coefficients with 95% confidence intervals in parentheses. FDR adjustment was performed across the two GO terms.

GSEA. Preranked GSEA was performed using gseapy with 10,000 permutations (minimum attainable P value, $1 \times 10^{-4}$). Genes were ranked by the t statistic for the *Lox*-residual coefficient from the corresponding gene-level regression models. FDR adjustment was performed across the two GO terms. Leading-edge genes are listed for the analyses excluding structural collagen genes.

Analyses describe cell-level associations within a single injured-tendon library. Abbreviations: GO, Gene Ontology; GSEA, gene set enrichment analysis; FDR, false discovery rate; z, standardization to a z-score.
